# Virus-induced ADP-ribosylation activates a conserved immune NADase

**DOI:** 10.64898/2026.12.10.772848

**Authors:** Valentin Conte, Hugo Vaysset, Christophe Rouillon, Alba Herrero del Valle, Jean Cury, Heddy Soufari, Aude Bernheim

## Abstract

SIRim domains are NADase immune effectors found across all domains of life, but the mechanisms that activate most SIRim-containing systems remain unclear. Here, we systematically surveyed SIRim-containing antiphage systems and identified NETI (NADase Effector Triggered by Infection-derived ADP-ribosylation), a conserved Macro–SIRim protein found in bacteria and eukaryotes. We demonstrate that bacterial NETI protects against phage infection by sensing virus-induced ADP-ribosylation, which triggers allosteric activation of the SIRim NADase and cellular NAD⁺ depletion. Cryo-EM structures of three NETI conformational states reveal a tetramer-wide allosteric mechanism coupling ADP-ribose sensing by the macrodomain to activation of the SIRim NADase. Phylogenetic analyses show that the Macro–SIRim architecture originated in bacteria and was subsequently horizontally transferred as a complete protein to eukaryotes. We further show that expression of eukaryotic NETI in *Dictyostelium discoideum* confers ADP-ribose-dependent NADase activity, establishing conservation of this biochemical function across domains of life. Given the central role of ADP-ribosylation in eukaryotic immunity and pathogenesis, our findings suggest that infection-induced ADP-ribosylation may constitute an infection-associated molecular pattern sensed across domains of life.

## Introduction

Recent discoveries in bacterial antiviral immunity have revealed unexpected mechanistic and evolutionary links with eukaryotic innate immunity^1–6^. These include ancestral immune domains, defined here as immune protein domains shared between bacterial and eukaryotic immunity^1–6^. Beyond establishing evolutionary relationships, conserved immune systems are increasingly providing experimentally tractable models to uncover eukaryotic immune functions and mechanisms^7,8^. For example, bacterial SIRim proteins were first identified as antiphage NADase effectors, and tracking their homologs across eukaryotes led to the identification of eukaryotic SIRim proteins, including the human protein SIRal, which was subsequently shown to participate in mammalian innate immunity^9^. Similarly, biochemical characterization of bacterial antiphage systems has provided a framework to investigate homologous PNP^10^ and TIR domains^11,12^ in eukaryotes. Together, this shows that dissection of bacterial immune systems can provide a way to understand the biology of less experimentally accessible eukaryotic proteins at both the biochemical and functional levels.

NAD⁺ and its derivatives have emerged as important components of conserved immune pathways, with NAD⁺ participating in bacterial antiviral immunity through several distinct mechanisms. It can be depleted by immune effectors^13–21^, converted into NAD-derived signaling molecules that activate downstream responses^22–27^, or used for ADP-ribosylation^28–30^, which represents the transfer of an ADP-ribose moiety onto targets. This modification, catalyzed by ADP-ribosyltransferases (ARTs), can be recognized by ADP-ribose-binding protein domains such as Macro, ARG, NADAR or SLOG domains^31^. In bacteria, ADP-ribosylation can itself function as an antiviral effector mechanism, as exemplified by the DarTG system^30,32^, which ADP-ribosylates phage DNA, while ADP-ribose-derived molecules can also act as immune signals, as in Thoeris^25,27^. In eukaryotes, ADP-ribosylation is widely used as a regulatory post-translational modification in innate immunity, through poly-ADP-ribose polymerases^33–36^ (PARPs), and is notably read by Macrodomain-containing proteins involved in antiviral responses^37,38^. Pathogens also exploit ADP-ribosylation to modify host proteins and manipulate cellular processes during infection^39^. Thus, ADP-ribosylation lies at the interface between immune defense and pathogenicity across domains of life.

The SIRim (sirtuin-like immune) domain is a conserved NADase present in multiple antiphage defense systems and in eukaryotic immune proteins^9^. SIRims catalyze the cleavage of NAD⁺ into ADP-ribose and nicotinamide, and in bacteria this activity can inhibit phage replication through NAD⁺ depletion^40^. Despite the identification of several SIRim-containing defense systems and the conservation of SIRim activity across domains of life, the mechanisms that regulate and activate most SIRim proteins remain unknown. In particular, SIRim domains are found in diverse protein architectures, raising the question of whether their associated domains act as upstream sensors of distinct infection-associated signals and whether these sensing mechanisms are conserved across domains of life.

Here, through a systematic analysis of bacterial SIRim proteins, we identify NETI (NADase Effector Triggered by Infection-derived ADP-ribosylation), a conserved Macro–SIRim antiphage protein. We show that NETI senses phage-induced ADP-ribosylation, which triggers allosteric activation of its SIRim NADase. Cryo-EM structures reveal the molecular basis of this activation, and phylogenetic and biochemical analyses show that the same Macro–SIRim protein is conserved in eukaryotes.

## Results

### SIRim proteins form a diverse family of antiphage NADases

Recent discoveries have revealed a large diversity of SIRim domain-containing antiphage systems in bacteria, such as Type I Thoeris^27^, Avs5^18^ or Lamassu^21^. This suggests that SIRim domains are frequently involved in bacterial immunity and led us to hypothesize that additional antiphage systems relying on a SIRim domain remain to be discovered. To systematically identify SIRim domain-containing proteins across bacteria, we built a profile Hidden Markov Model (HMM) modeling the SIRim domains found in diverse known antiphage systems. We queried this profile against a database of 32,798 bacterial genomes, identifying 12,605 unique SIRim domain-containing protein sequences. To map the diversity of the identified hits, we built a phylogenetic tree including 5,096 representative SIRim domain amino acid sequences, plus 186 additional non-immune-related sirtuins included as an outgroup (**Fig. 1a**, **Supplementary Table 1**). Using phylogenetic tree topology, protein domain architecture and genomic context, we classified identified SIRim domain-containing proteins into diverse families. DefenseFinder^41^ annotations identify several SIRim families corresponding to known antiphage systems (**Fig. 1a**; third ring, grey clades). To look for novel candidate antiphage systems, we annotated the phylogenetic tree with two complementary predictors of bacterial immune function: the defense score, which measures genomic association with known antiphage systems, and GeneCLR_DF_^42^, a deep learning predictor of bacterial antiphage genes. Across the SIRim clade, defense and GeneCLR_DF_ scores were consistently high in all subclades, collectively supporting the hypothesis that bacterial SIRims are predominantly involved in immune functions (**Fig. 1a**). We defined 14 families of novel SIRim domain-containing candidate antiphage systems (**Fig. 1a**, third ring; red-shaded clades). We named the systems using the SIRim prefix except for NETI, AbiH, Dsr3 and Dsr4, that resemble known Dsr1/2 in architecture. These systems display diverse architectures, with SIRim associated with Macro, CHAT peptidase and AAA+ ATPase domains, as well as recurrently with TIR domains and TPR repeats (**Fig. 1b**). This typology captures only the most widespread SIRim-containing systems, leaving still many rarer variants unexplored. Overall, sensitive homology search and phylogenetic analyses uncovered extensive diversity within the SIRim family and suggest that SIRim proteins are broadly involved in bacterial immunity.

**Figure 1.**
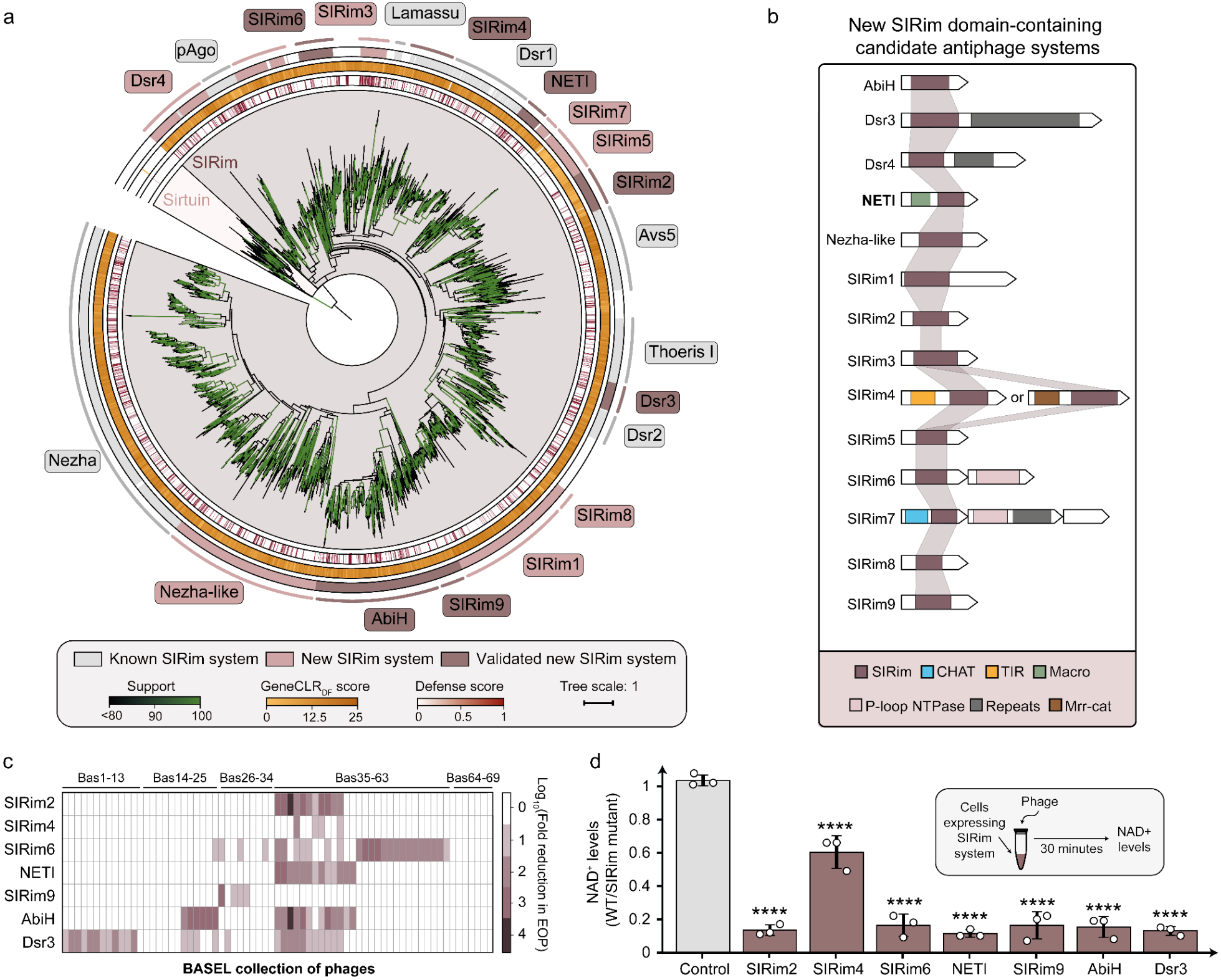
Bacterial SIRim-containing proteins form a diverse family of antiphage NADases. **a.** Phylogenetic tree of SIRim domain sequences found in bacterial and archaeal genomes. The tree contains representative sequences of the SIRim domain (n=5,096) and additional non-immune sirtuins sequences as an outgroup. Inner rings indicate defense score (red shades) and GeneCLR_DF_ score (orange shades; GeneCLR_DF_ score > −0.74: 99% precision, 92.4% recall). Known defense systems are shown in grey; newly defined systems are shown in shades of red. Branch support (UltraFast Bootstrap) is shown in shades of green. **b.** Domain architecture of SIRim-containing systems. **c.** Heatmap representing the fold reduction in Efficiency of Plating (EOP) of validated systems against the BASEL collection of phage. Data corresponds to the mean over n = 3 biological replicates. **d.** Luminescence-based quantification of NAD⁺ levels in *E. coli* cells following phage infection at MOI = 10 (30 minutes post-infection). For each system, data is shown as the ratio of NAD⁺ levels in catalytically inactive mutant (see Supplementary Table 4) versus wild-type systems. The control corresponds to the ratio between two phage-sensitive strains. Data corresponds to mean ± s.d. (n = 3 biological replicates). Statistics: one-way ANOVA with Dunnett’s multiple-comparison test versus the control; ****p < 0.0001 (adjusted).

Given that the newly defined bacterial SIRim families are predicted to function as immune proteins, we sought to determine whether they confer antiphage activity. To this end, one or two homologs from each clade were cloned under an L-arabinose-inducible promoter and screened against the BASEL collection^43^, a collection of 69 phages mirroring the diversity of *E. coli* phages. Antiphage activity was quantified by plaque assay by comparing the tested strain to an RFP control. We detected antiphage activity against BASEL phages in 7 SIRim families among the 14 we tested (**Fig. 1c**, **Supplementary Fig. 1 and 2, Supplementary Table 1**). While most of them protect against T4-like phages, SIRim6, SIRim10, Dsr3 and AbiH confer protection against Drexlervirideae, Siphoviridae, Demerecviridae or other Myoviridae (**Fig. 1c**). For these seven validated systems, both mutation of the SIRim catalytic residues and inactivation of the sensor (domains/partners) by mutation or deletion resulted in a loss of defense activity, demonstrating that all identified domains and protein partners are required for antiphage activity (**Supplementary Fig. 1 and 2**). As all these systems display growth arrest at high MOI (**Supplementary Fig. 2**) and inhibit phage replication (**Supplementary Fig. 3a**), we hypothesized that the SIRim domain could act as a strong NADase like in known systems^13,20,40^. To test this, we measured the cellular NAD⁺ levels during infection (at MOI = 10) in cells expressing either wild-type or catalytic mutant systems. We observed that, compared to a control condition, all SIRim-containing defense systems exhibited a strong depletion of NAD^+^ levels at 30 minutes post-infection (**Fig. 1d**), as exemplified by SIRim2 where NAD^+^ levels drop by 9.4-fold when compared to its catalytic mutant (**Fig. 1d**). Together with already known SIRim systems, these results suggest a conserved biochemical activity of the SIRim domain as an immune NADase effector.

**Figure 2.**
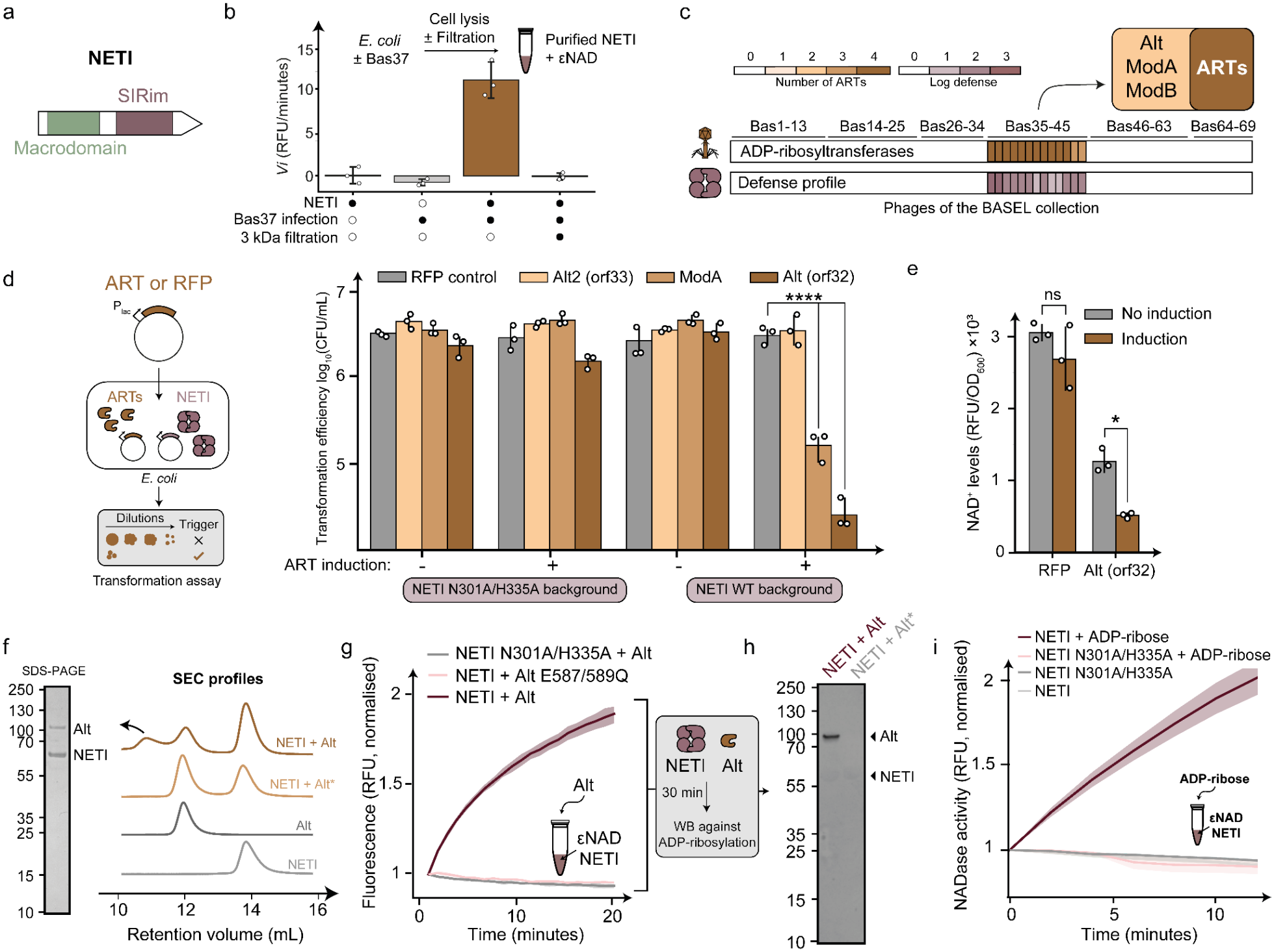
Phage-induced ADP-ribosylation activates NETI NADase activity. **a.** Schematic representation of the NETI system. **b.** Fluorescence-based measurement of NADase activity using 5 µM purified NETI supplemented with lysates from *E. coli* MG1655 infected or uninfected with Bas37, with or without 3-kDa filtration. The y axis displays the initial velocity (*Vi*) of the reaction. Data represent mean ± s.d. of n = 3 biological replicates. **c**. Comparative genomic analysis of BASEL collection phages. Top: presence/number of ART-encoding genes per phage. Bottom: fold reduction in efficiency of plating (EOP) relative to control. **d.** Transformation efficiency (CFU/mL, log₁₀) of *E. coli* expressing NETI or catalytically inactive NETI (±0.1 mM IPTG), transformed with RFP control, Alt(orf32), Alt2(orf33), ModA. Statistics: one-way ANOVA with Dunnett’s test (one-sided, H₁: condition < RFP control), performed within the IPTG-induced condition. ****p < 0.0001. Data represent mean ± s.d. of n = 3 biological replicates. **e.** Luminescence-based measurement of NAD+ levels in *E. coli* cells at 30 min for NETI co-expressed with RFP (control) or Alt. NETI and the indicated proteins were induced with 0.2% arabinose and 0.1 mM IPTG. Statistics: paired one-tailed t-test on log₂-transformed ratios (H₁: ratio decreases at 30 min), Holm-corrected for 2 comparisons. ns, p ≥ 0.05; *p < 0.05. Data represent mean ± s.d. of n = 3 biological replicates. **f.** Size-exclusion chromatography of purified NETI, Alt or Alt E587Q/E589Q mutant (Alt*). The SDS–PAGE corresponds to the fractions of the higher molecular mass peak in the NETI+ Alt. **g.** Fluorescence-based measurement of NADase activity with 5 µM purified NETI (WT or N301A/H335A mutant) and 5 µM Alt (WT or E587Q/E589Q mutant) in the presence of εNAD. Data represent mean ± s.d. of n = 3 biological replicates. **h.** Western blot detecting mono-ADP-ribosylation after 30 minutes reaction of Alt (WT or E587Q/E589Q mutant) with NETI. **i.** Fluorescence-based NADase activity assay of purified NETI in the presence of 1 mM ADP-ribose. Data represent n = 3 replicates; mean ± s.d.

### NETI is triggered by viral ADP-ribosyltransferases

Among the newly identified SIRim systems, NETI stood out because it combines the SIRim NADase effector with a macrodomain, an ADP-ribose-binding module (**Fig. 2a)**. We therefore focused on NETI to determine how its NADase activity is regulated and triggered upon infection. We hypothesized that NETI’s macrodomain could bind ADP-ribosylated derivatives produced during infection. Such derivatives may exist as free small molecules or as covalent modifications linked to macromolecules (i.e., ADP-ribosylated proteins). As previous studies have demonstrated that small molecules derived from ADP-ribose, isolated from cell lysates using a 3-kDa molecular-weight-cutoff filter, can activate antiphage defense systems *in vitro*^24,27^, we purified NETI (**Supplementary Fig. 3b**) and assessed its NADase activity against a filtrated fraction and a whole-cell lysate fraction. NADase activity was monitored using εNAD, a protofluorescent NAD⁺ analogue that becomes fluorescent upon cleavage. When NETI was incubated with total lysate from Bas37-infected *E. coli*, NADase activity was readily detected (**Fig. 2b**). However, when NETI was stimulated with the same lysate filtered through a 3-kDa cutoff, no NADase activity could be detected (**Fig. 2b**). These results suggest that NETI recognizes a macromolecular substrate rather than a small molecule, leading us to hypothesize that NETI senses phage-induced ADP-ribosylation.

Consistent with this hypothesis, a search for ADP-ribosyltransferases (ARTs) across the BASEL phage collection revealed that these proteins were restricted to T4-like phages^39^, which are also the phages against which NETI provides protection (**Fig. 2c**). To test whether Bas37-encoded ARTs could directly trigger NETI, we designed a transformation-efficiency assay in which activation of NETI with a co-expressed phage ARTs is expected to reduce colony formation (**Fig. 2d**, left). To this end, we used two recipient strains expressing either wild-type NETI or a catalytically inactive mutant and transformed them with IPTG-inducible plasmids encoding individual Bas37 ARTs or an RFP control. Transformation efficiencies were similar across control conditions, whereas expression of one of the three tested ARTs specifically reduced transformation efficiency in cells expressing wild-type NETI (**Fig. 2d**, right). These results identify Alt (orf32, hereafter Alt), but not ModA or Alt2 (orf33), as NETI triggers *in vivo*. Because NETI and Alt could be maintained together in the same cells in the absence of induction, we next examined the consequences of their acute co-expression. Co-induction of NETI and Alt caused a pronounced growth delay (**Supplementary Fig. 3c**) together with a decrease in cellular NAD⁺ levels (**Fig. 2e**). Together, these experiments demonstrate that, *in vivo*, phage ADP-ribosyltransferases activate NETI, leading to NAD⁺ depletion.

### ADP-ribosylation activates NETI *in vitro*

Having identified Alt as a NETI trigger *in vivo*, we next asked how Alt might activate NETI. We purified the wild-type Alt and a catalytic mutant (**Supplementary Fig. 3d**). Consistent with previous studies, we confirmed that Alt is natively ADP-ribosylated and verified that the catalytically inactive Alt mutant does not exhibit any mono-ADP-ribosylation (**Supplementary Fig. 3d**). We then tested whether NETI and Alt physically interact. Size-exclusion chromatography revealed a new higher-molecular-weight peak upon co-incubation of the two proteins, consistent with complex formation (**Fig. 2f**). We observed that NETI and the catalytic mutant of Alt do not form any higher-molecular-weight complexes, suggesting that the formation of this complex is dependent on the presence of the ADP-ribosyl moiety. Furthermore, co-incubation of NETI with wild-type Alt triggers NETI’s NADase activity, which we do not observe when using the catalytically inactive Alt or the NETI catalytically inactive mutant (**Fig. 2g**). These results indicate that Alt can directly activate NETI. We next asked whether this activation resulted from direct ADP-ribosylation of NETI by Alt. To test this, we monitored the ADP-ribosylation state of NETI after co-incubation with Alt. No detectable modification of NETI was observed (**Fig. 2h**), supporting a model in which NETI recognizes the native mono-ADP-ribosylation (MARylation) carried by Alt rather than being ADP-ribosylated itself.

Finally, because free ADP-ribose is commonly used to probe recognition by macrodomains^44,45^, we tested whether it could activate NETI directly. Addition of free ADP-ribose stimulated NETI NADase activity (**Fig. 2i**), indicating that ADP-ribose is sufficient as a minimal activating ligand. We then quantified the sensitivity of NETI to free ADP-ribose and measured an EC₅₀ of 1.2 mM (**Supplementary Fig. 3e**), consistent with relatively low-affinity recognition. This suggests that free ADP-ribose may contribute to NETI activation only when produced at high local concentrations. Because NETI itself cleaves NAD⁺ to generate ADP-ribose, this raises the possibility of a positive-feedback mechanism amplifying NETI activity. Consistent with this model, addition of NAD⁺ to dialyzed lysates from phage-infected cells strongly potentiated activation of purified NETI (**Supplementary Fig. 3f**). Together, these results support a model in which NETI is activated by ADP-ribosylation and may subsequently amplify its own activity through ADP-ribose generated by SIRim domain mediated NAD⁺ cleavage.

### NETI is activated through an allosteric conformational switch

To understand the structural basis of NETI activation, we determined four conformational states by cryo-electron microscopy: an apo state at 2.75 Å resolution, an ADP-ribose-bound activated state at 3.20 Å, and two closely related nucleotide-associated processing-like states at 2.63 Å and 2.9 Å (**Fig. 3a**; **Supplementary Fig. 4 and 5**). The latter two states were resolved from the same ADP-ribose-stimulated dataset. Given the structural similarities between the two nucleotide-associated processing-like states, only the best-resolved state was used for the study. In all three states, NETI forms a C2-symmetric tetramer stabilized by two major oligomerization interfaces involving the SIRim domains and C-terminal three-helix bundles (CTDs) (**Fig. 3a**). In all protomers, the SIRim catalytic sites are not equivalent. A gating loop positioned at the entrance of the SIRim catalytic pocket (residues 432–444) adopts a permissive orientation in two diagonally opposed protomers, whereas its locked conformation in the remaining two retracts key NAD⁺-interacting residues from the binding pocket (**Fig. 3b**). This gating reveals an inherent asymmetry of the SIRim sites within the tetramer (**Supplementary Fig. 6a**). NETI is therefore preorganized to accommodate NAD⁺ in only two of its four catalytic sites, even prior to signal recognition. Whether this persistent structural asymmetry reflects a fixed division of catalytic roles or a dynamic regulatory mechanism remains to be determined.

**Figure 3.**
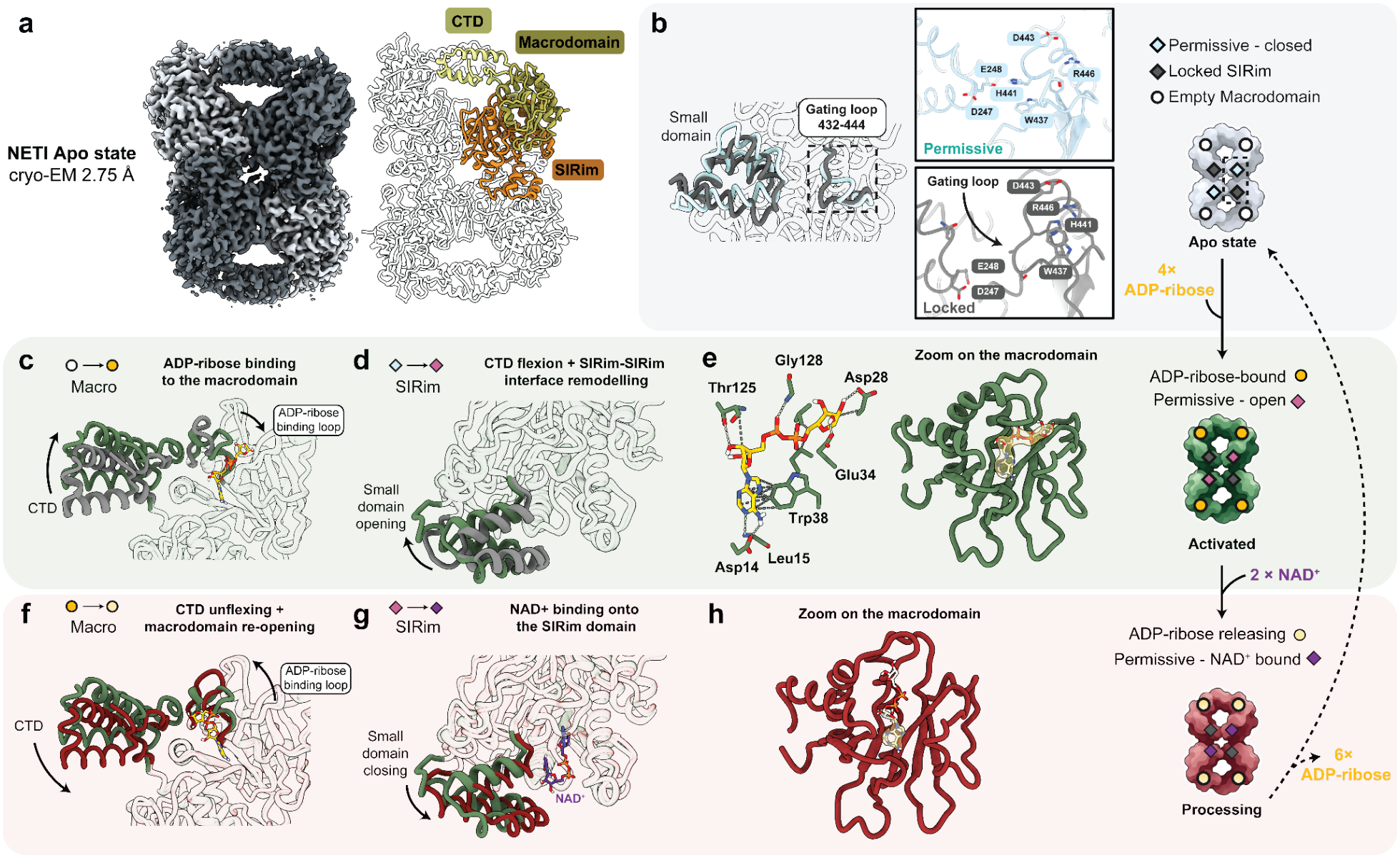
NETI activation requires allosteric opening of the SIRim catalytic site. **a.** Cryo-EM density map of the NETI tetramer in the apo form (resolution: 2.75 Å) with a cartoon representation of the tetramer with one subunit colored highlighting the SIRim, macrodomain, and CTD domains. **b.** Zoomed view of the SIRim catalytic site in the apo form, revealing site asymmetry and a detailed view of the gating loop. **c.** Displacement of the ADP-ribose binding loop and CTD in the activated conformation upon ADP-ribose binding. **d.** Movement of the small domain opening the SIRim catalytic site in the activated conformation upon ADP-ribose binding. **e.** Zoomed view of ADP-ribose binding within the macrodomain in the activated conformation, showing key binding residues and the corresponding density map. **f.** Reopening of the ADP-ribose binding loop and return to the apo position for the CTD in the processing conformation upon NAD⁺ processing. **g.** Movement of the small domain closing onto nucleotide in the processing conformation (with NAD⁺ docked at the density location). **h.** Zoomed view of ADP-ribose binding within the macrodomain in the processing conformation, with the corresponding density map only visible for the adenine moieties while the distal portions become markedly disordered.

ADP-ribose binding induces a striking rearrangement of the tetramer. In the ADP-ribose-bound activated structure, all four macrodomains accommodate ADP-ribose (**Supplementary Fig. 6b**), with well-resolved density encompassing the entire ligand (**Fig. 3c and 3e**). Ligand recognition is accompanied by closure of the ADP-ribose-binding loop spanning residues 122–134, which stabilizes the ADP-ribose diphosphate moiety through backbone-mediated interactions (**Fig. 3c and 3e**). This local rearrangement is accompanied by extensive, coordinated movements throughout the tetramer, ultimately remodeling the SIRim catalytic pockets, exposing the catalytic clefts in the two permissive protomers (**Fig. 3d**). The absence of nucleotide density in the exposed SIRim pockets is consistent with a substrate-accepting conformation. To identify the structural elements responsible for this transition, we mapped per-residue Cα displacements between aligned apo and activated protomers (**Supplementary Fig. 6c**). Remarkably, the structural cores of both Macro and SIRim remain largely unchanged. Instead, conformational changes are concentrated in four peripheral elements: the ADP-ribose-binding loop 122–134 (5.5 Å), the CTD (16 Å), a helix–loop element at the SIRim–SIRim interface (residues 350–380; 15.6 Å), and the SIRim small domain (9.5 Å). This restricted distribution of conformational mobility suggests that NETI transmits the activating signal through specialized structural elements spanning the tetramer rather than extensive rearrangements of the sensing and catalytic domain cores.

Upon ADP-ribose binding, closure of the ADP-ribose-binding loop strengthens its interactions with the adjacent CTD within the same protomer (**Supplementary Fig. 6d**), accompanying a pronounced flexion of the C-terminal bundle (**Fig. 3f**). Flexion of the opposing CTDs alters their relative inclination, triggering translation of the helix–loop element spanning residues 350–380 at the SIRim–SIRim interface (**Supplementary Fig. 6e**), driving the rotation of the SIRim small domain. The resulting movement of all four small domains makes accessible the two sites with permissive gating loops (**Fig. 3g**). These observations identify the oligomerization interfaces as candidate mechanical relays coupling ADP-ribose recognition to SIRim catalytic-site opening. Deletion of the CTD and mutation of key conserved residues within the macrodomain (W37A, P26A and P121A) that mediate ADP-ribose binding abolish NETI activity (**Supplementary Fig. 6f**), further supporting that both ADP-ribose binding and CTD flexion and tetramerization are essential for NETI activation. Unlike most SIRim proteins, such as ThsA, which activate through protein-induced rearrangements and signal-induced filament assembly^13,46^, NETI achieves coordinated activation within a preassembled tetramer while maintaining persistent asymmetry between its catalytic sites.

The processing-like structure reveals a further rearrangement in which the two accessible SIRim pockets contain nucleotide-like density and their small domains return to a closed conformation accompanied by a near-complete return of the CTDs to their apo-like arrangement (**Fig. 3f**). Although this density is well resolved through the adenosine moiety and proximal phosphate, its distal portion remains insufficiently defined to establish the identity or chemical state of the bound nucleotide. As ADP-ribose, but not NAD⁺, was added to the sample, we propose that ADP-ribose mimics a late stage of NAD⁺ hydrolysis, stabilizing a product-release-like conformation. Strikingly, this coincides with the reopening of the ADP-ribose-binding loops in all four macrodomains (**Fig. 3h**). The loops disengage from the ligand diphosphates, leaving the adenine moieties well resolved while the distal portions become markedly disordered (**Fig. 3f,h**). Thus, the conformational transition associated with SIRim closure is coupled to destabilization of ADP-ribose binding, suggesting a mechanism by which the sensing module could be reset following catalytic-site engagement. Together, these structures reveal how a preassembled NETI tetramer couples ADP-ribose recognition to asymmetric SIRim NADase activation through coordinated movements of its oligomerization interfaces, providing a structural basis for how phage-induced ADP-ribosylation is converted into NAD⁺ depletion.

### NETI is a conserved ADP-ribosylation-triggered NADase

Having established the molecular mechanism of bacterial NETI activation, we next asked whether this Macro–SIRim architecture is conserved beyond bacteria. Homology search for bacterial NETI homologs in a database comprising bacterial, archaeal and eukaryotic proteomes revealed the existence of NETI homologs encoded in diverse eukaryotic genomes (**Supplementary Table 2**). Eukaryotic NETI homologs harbor the exact same domain architecture as bacterial NETI homologs: an N-terminal Macrodomain associated with a C-terminal SIRim domain (**Fig. 4a**). Key synapomorphies (i.e., shared and derived traits) defining the NETI lineage are also conserved in eukaryotic NETI homologs. These include CTD-mediated tetramerization and conserved ADP-ribose-binding residues within the macrodomain (**Fig. 4b**). To assess the precise direction of transfer, we re-constructed the phylogeny of NETI using both bacterial and eukaryotic homologs. Across multiple trees based on either the Macrodomain, the SIRim domain or the full-length protein, eukaryotic NETI homologs are consistently found nested within the bacterial NETI clade. In addition to this, we could not identify any archaeal homologs, suggesting that NETI is more likely to have been transferred horizontally rather than vertically. Together, this suggests that NETI probably emerged in bacteria and was later horizontally transferred to eukaryotes, such that bacterial and eukaryotic NETI proteins are xenologs^47^ (homologs related through horizontal gene transfer) (**Fig. 4d, Supplementary Fig. 7a**). Consistent with this, phylogenetic analyses of the NETI Macro and SIRim domains, performed individually, showed that in both cases each domain from bacterial and eukaryotic homologs form a monophyletic group (**Supplementary Fig. 7a**). This supports a single evolutionary origin of the NETI domain architecture, rather than its independent assembly through convergent evolution. Altogether, these analyses support an evolutionary scenario through which the association between a Macrodomain and a SIRim domain would have emerged once in bacteria, and would have been transferred as a full protein to eukaryotes.

**Figure 4.**
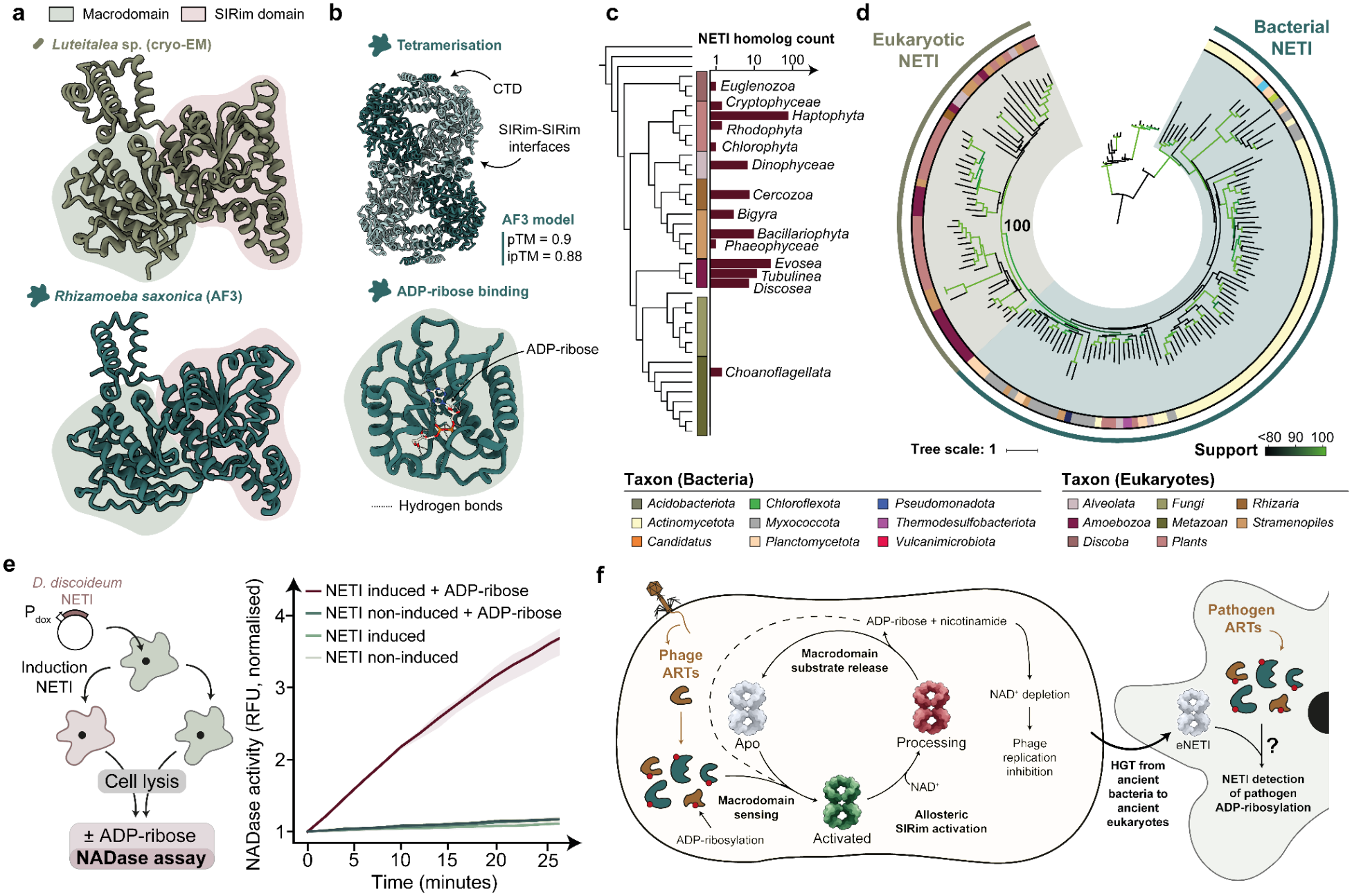
Eukaryotic NETI retains the structural and biochemical features of bacterial NETI. **a.** Structural comparison of the bacterial cryo-EM monomeric NETI structure with an AlphaFold3-predicted model of a representative eukaryotic NETI homolog. **b.** AlphaFold3 prediction of *Rhizamoeba saxonica* NETI tetramer and its macrodomain bound to ADP-ribose. **c.** Taxonomic distribution of eukaryotic NETI homologs. **d.** Phylogenetic tree of eukaryotic NETI (blue clade, n = 61) and prokaryotic NETI (khaki clade, n = 98) proteins, rooted with sirtuins (n = 19). Branch support (UltraFast Bootstrap) shown in shades of green. Inner ring indicates host organism phylum for both eukaryotic and prokaryotic homologs. **e.** Fluorescence-based measurement of NADase activity with lysates of *Dictyostelium discoideum* ± induction of NETI expression and ± ADP-ribose stimulation. Data represent mean ± s.d. of n = 3 biological replicates. **f.** Schematic model depicting mechanism of NETI activation and conservation across bacteria and eukaryotes.

These findings raised the question of how widespread NETI is across the tree of life. To address this, we examined its occurrence across representative major lineages of both eukaryotes and bacteria. Prokaryotic NETI is predominantly found in Actinomycetota (∼95% of detected homologs), with additional homologs in Myxococcota and Planctomycetota species (**Fig. 4c and 4d**). Interestingly, the closest homologs of eukaryotic NETI are enriched in Myxococcota and Planctomycetota, suggesting that horizontal transfer from one of these bacterial lineages may have introduced NETI into eukaryotes. In contrast, eukaryotic NETI homologs are widely distributed across eukaryotic phyla, occurring in all major clades except Opisthokonta, where they are only identified in choanoflagellates (**Fig. 4c**). NETI appears to have been acquired in eukaryotes only once, as all eukaryotic homologs form a single clade. This suggests that the transfer probably occurred in an ancient eukaryotic ancestor, prior to the divergence of the major eukaryotic lineages. Taken together, our results indicate that the eukaryotic NETI lineage originated from an ancient horizontal gene transfer event from bacteria to eukaryotes, followed by its subsequent loss in several eukaryotic lineages.

The high conservation of both NETI functional domains and key residues across the protein (**Supplementary Fig. 7b**) suggested that its biochemical activity might also be conserved in eukaryotes. To test this, we focused on *Dictyostelium discoideum*, an amoeba that naturally encodes eukaryotic NETI. We complemented a *D. discoideum* AX4 strain carrying a NETI transposon insertion with a doxycycline-inducible eukaryotic NETI construct, allowing controlled expression of the protein. We then measured NADase activity in cell lysates in the presence or absence of ADP-ribose using εNAD as a fluorescent substrate (**Fig. 4e**). Fluorescence was detected only in lysates from doxycycline-induced cells supplemented with ADP-ribose, indicating that eukaryotic NETI retains ADP-ribose-dependent NADase activity, as observed for bacterial homologs. Together, these results show that ADP-ribose-dependent NADase activity is conserved between bacterial and eukaryotic NETI, despite their long evolutionary divergence.

## Discussion

Here, we uncover the immune mechanism of bacterial NETI in which infection-associated ADP-ribosylation is sensed by the macrodomain and triggers a tetramer-wide conformational switch that activates the SIRim effector, thus promoting cellular NAD⁺ depletion (**Fig. 4f**). The NETI Macro-SIRim architecture was horizontally transferred from bacteria to eukaryotes, where it retains ADP-ribose-dependent NADase activity in *D. discoideum*. Together, these findings define NETI as a conserved Macro–SIRim protein coupling ADP-ribosylation sensing to NADase activity across domains of life.

In bacteria, NETI detects ADP-ribosylated macromolecules generated during phage infection by phage ADP-ribosyltransferases such as Alt, leading to NAD⁺ depletion and the production of nicotinamide and free ADP-ribose. Because free ADP-ribose also activates NETI, we hypothesize that NETI could act as a self-amplifying immune protein: an initial infection-associated ADP-ribosylation signal would trigger activation, and the ADP-ribose released by its own effector domain would further fuel a feed-forward cascade culminating in progressive cellular NAD⁺ depletion. The processing-like conformation further suggests that catalytic-site engagement is coupled to weakened ADP-ribose coordination, potentially allowing NETI to reset and be re-activated in an ADP-ribose-rich environment. This provides a structural basis for the amplification hypothesis, as weakening of ADP-ribose coordination at the end of the catalytic cycle could allow NETI to respond repeatedly to the ADP-ribose it generates, reinforcing the feed-forward loop.

NETI provides a mechanistically resolved example of ancestral immunity in which the same immune protein is conserved between bacterial and eukaryotic xenologs. Both the NETI macrodomain and the SIRim domain are specific to NETI. No alternative domain combinations have been observed, suggesting that coupling between the macrodomain sensor and the SIRim effector imposes strong mechanistic constraints on NETI architecture. Consistent with this, conservation extends beyond the Macro–SIRim architecture to the structural elements mediating their allosteric coupling, suggesting that not only the sensing and effector components, but also the structural framework connecting them, has been maintained throughout evolution. Expression of *D. discoideum* NETI confers ADP-ribose-dependent NADase activity, demonstrating retention of the core biochemical function in eukaryotes. Eukaryotic NETI homologs are distributed across diverse lineages, raising the question of whether this conserved biochemical activity also contributes to immunity. ADP-ribosylation is repeatedly involved in eukaryotic host–pathogen interactions, both as an antiviral modification deployed by hosts^37,48,49^ and as a virulence strategy used by pathogens to evade immune responses^50–52^. As an anti-defense strategy, viruses encode macrodomains that remove host ADP-ribosylation in order to suppress immune activation^35,38,53,54^. It is therefore plausible that eukaryotic NETI proteins similarly sense infection-associated ADP-ribosylation, but establishing this will require directly testing their function during infection in *D. discoideum* or other NETI-containing eukaryotes.

Our findings raise the possibility that infection-induced ADP-ribosylation constitutes a recurrent infection-associated signal across domains of life. NETI may therefore represent a form of effector-triggered immunity in which cells detect a biochemical consequence of infection rather than a pathogen-specific molecular structure. The diversity of SIRim architectures uncovered here further suggests that a conserved NADase effector can be coupled to multiple upstream sensing modules, providing a tractable framework to investigate how distinct infection signals converge on a common immune output. More broadly, this work illustrates how mechanistic dissection of bacterial immune systems can reveal the molecular logic of homologous immune proteins across the tree of life.

## Material and Methods

### Systematic phylogeny of SIRim-containing proteins

A curated and comprehensive profile Hidden Markov Model (HMM) modeling the SIRim domain was initially built by performing eight rounds of iterative, domain-level, profile HMM searches using HMMER hmmsearch algorithm^55,56^ (v3.3.2) against a database of bacterial, archaeal and eukaryotic genomes. This database corresponds to the one described in Bonhomme, Vaysset et al. (2025) and assembles 4,616 eukaryotic and 22,803 bacterial genomes from Genbank downloaded in January 2022, as well as 2,835 archaeal genomes including GTDB (January 2023) and inhouse genomes^9,57,58^. Iterative profile HMM search was seeded using a profile HMM modeling the SIRim domain of SIRal (formerly named FAM118b) animal orthologues (n=453) fetched from NCBI. At each round, hits were filtered on E-value (≤1e-5), bit score, profile coverage (≥60%; ≥80% in round 2) and protein length (200–2,300 aa). The aligned hit regions were extracted, clustered with MMseqs2^59^ (v15.6f452; 60–90% identity, 80–90% coverage), aligned with MUSCLE^60^ (v5.1, ‘-super5’), and used to build the profile HMM of the next round. The first four rounds of iterative profile HMM search were performed against eukaryotic genomes only leading to identify n=973 hits (round 4; bit score >100). The last four rounds were run on the three-domain database with a bit-score threshold of 20 (rounds 5–7) and 55 (round 8), and expanded the set to n=8,702 hits at round 8.

The bacterial SIRim domain sequences from the final round of iterative search were pooled with the domains of AbiH-family proteins as defined by the AbiH (PF14253) profile HMM from Pfam^61^. The pooled set was clustered with MMseqs2 at 80% identity and 80% coverage (n=3,748 representative sequences), aligned with MUSCLE (‘-super5’), and the SIRim domain boundaries were defined by manually trimming the alignment. The final, curated, profile HMM built from this trimmed alignment was searched with hmmsearch (v3.4) against an updated database of 32,798 complete bacterial genomes from RefSeq (May 2023) and of the 2,835 archaeal genomes described in the previous paragraph^58,62^. Hits were retained if they had an E-value ≤1e-5, a bit score >20, profile coverage >60% and protein length of 100–1,500 aa, giving n=12,605 SIRim domain-containing proteins in total. The SIRim domain of each hit was extracted from the hmmsearch alignment coordinates.

### Phylogenetic inference

The SIRim domain sequences of the n=12,605 hits were clustered with MMseqs2^59^ (v15.6f452; ‘easy-cluster’, 95% identity, 95% coverage, ‘--cov-mode 0’), giving n=5,096 representative sequences. These were combined with n=186 sirtuin (SIR2, PF02146) sequences as outgroup (n=5,282 sequences in total). Sequences were aligned with MUSCLE^60^ (v5.1, ‘-super5 -perm abc -perturb 0’) and trimmed with ClipKIT^63^ (‘-m gappy -g 0.99’, v2.12.1; Steenwyk et al), leaving 760 sites. A maximum-likelihood tree was inferred with IQ-TREE 2^64^ (v2.2.0.3). The substitution model was selected automatically with ModelFinder^65^ (‘-m TEST’; best fit by Bayesian Information Criterion (BIC): WAG+F+G4). Branch supports were computed with 1,000 ultrafast bootstrap replicates^66^. The search was run for up to n=3,300 iterations. The tree was visualized and annotated in iTOL^67^. Each leaf was annotated with its defense scores^41^ and its GeneCLR_DF_ scores^42^. Protein domains were annotated with hmmsearch (v3.4, ‘--cut_ga’) against Pfam-A profile HMMs^68^. SIRim systems were defined manually from the tree topology, the domain content and the genes partnering with the SIRim protein.

### Strains and plasmids

*Escherichia coli* K-12 MG1655 was cultivated at 37°C in LB Miller (or Lennox) broth with shaking at 180 rpm. Where appropriate, the medium was supplemented with carbenicillin (50 μg/mL) and/or kanamycin (50 μg/mL). *Dictyostelium discoideum* strains were obtained from the Dicty Stock Center and maintained according to standard procedures^69,70^. Cells were grown either axenically in liquid medium or in association with bacteria at 22°C. All strains and plasmids used in this study are listed in **Supplementary Table 4**.

### Cloning

DNA fragments encoding for SIRim-containing defense systems were synthesized commercially (GenScript) and cloned into the pBbA8a vector. When appropriate, subcloning of the insert into the purification plasmid pET18a was performed using NEBuilder® HiFi DNA Assembly (New England Biolabs), following the manufacturer’s instructions. For mutant generation, site-directed point mutations were generated by inverse PCR using primers carrying the desired mutations at their 5′ ends, followed by phosphorylation and ligation (KLD reaction, New England Biolabs). All oligonucleotides used in this study are listed in **Supplementary Table 4**.

### Phage amplification and titer

Phages were amplified using *Escherichia coli* K-12 MG1655 as a sensitive host. An overnight culture of *E. coli* MG1655 was diluted 1:100 into LB broth and incubated at 37 °C until the optical density (OD₆₀₀) reached 0.2. Phage lysate (10-50 µL) was then added, and incubation was continued at 37 °C until complete bacterial lysis was observed. The lysate was filtered through a 0.22 µm pore-size filter. Filtered phage stocks were stored at 4 °C and titrated against *E. coli* MG1655 before every experiment using the small-drop plaque assay protocol.

### Small-drop plaque assay and Log10 Fold reduction in EOP calculation

For phage titer determination, 400 µL of an overnight culture of *Escherichia coli* K-12 MG1655 was mixed with 20 mL of molten LB soft agar supplemented with 10 mM MgCl₂, 10 mM CaCl₂ (0.7 % agar, w/v; cooled to ∼45 °C) and poured onto LB agar plates. After solidification, 3 µL drops of serial ten-fold dilutions of each phage suspension (10⁻¹ to 10⁻⁷) were spotted onto the surface. Once the drops had dried, plates were incubated at 37 °C overnight, and plaques were counted to determine phage titer (PFU/mL). To evaluate the defense activity, phage titers were determined on both the sensitive *E. coli* MG1655 strain and each test strain carrying a putative defense system induced with 0.2% L-arabinose. The Log10 Fold reduction in EOP value was calculated as the log₁₀ ratio of the titers on the sensitive and test strains, where higher values indicate stronger defense activity.

### Growth curve assays

Liquid infection assays were performed in 96-well microtiter plates to monitor bacterial growth kinetics in the presence of phage. Assays were conducted on the different validated SIRim-containing defense systems. Overnight bacterial cultures were diluted 1:100 into fresh LB medium supplemented with 10 mM MgCl₂, 10 mM CaCl₂, appropriate selective antibiotics and 0.2% arabinose. Cultures were incubated at 37 °C with agitation until mid-log phase (OD₆₀₀ = 0.2–0.4). All cultures were then adjusted with fresh supplemented LB medium (10 mM MgCl₂, 10 mM CaCl₂, selective antibiotics, and 0.2% arabinose) to OD₆₀₀ of 0.2. For the infection, 180 µL of each bacterial culture was transferred into individual wells of a sterile, flat-bottom, 96-well plate. Phages were added at the desired multiplicity of infection (MOI) by introducing 20 µL of a 10× phage stock suspension to each well, yielding a final reaction volume of 200 µL per well. Then, optical density was recorded at 37 °C using a Tecan Infinite plate reader operating in kinetic mode, with readings taken every 5 min for 6 h. For co-expression growth-curve experiments involving the NETI wild-type or mutant system together with Alt orf32, overnight cultures were diluted 1:100 into fresh LB medium supplemented with carbenicillin, kanamycin, and 1% glucose. Cultures were grown at 37 °C with agitation to mid-log phase (OD₆₀₀ = 0.2–0.4), then washed and resuspended in LB medium supplemented with carbenicillin, kanamycin, 0.2% (w/v) arabinose and 0.1 mM IPTG. All cultures were adjusted to OD₆₀₀ = 0.2 prior to measurement. Then, optical density was recorded at 37 °C using a Tecan Infinite plate reader operating in kinetic mode, with readings taken every 5 min for 6 h.

### *In-vivo* quantification of NAD⁺ levels

*E. coli* MG1655 cells encoding an RFP control, a wild-type SIRim system, or a mutant system were infected at an MOI of 10 with phages against which they display defense. After 30 minutes of infection, NAD⁺ levels were quantified using the NAD/NADH-Glo™ Assay Kit (Promega). More precisely, samples were collected on dry-ice or processed immediately after the end of the experiment to prevent NAD⁺ degradation. For quantification, 50 µL of each infected culture was transferred into wells of a white opaque 96-well plate. Reactions were initiated by adding 50 µL of NAD/NADH-Glo™ reagent prepared according to the manufacturer’s instructions. Plates were incubated for 30 minutes at room temperature in the dark. Luminescence was recorded using a plate reader (Tecan Infinite) set for integrated luminescence detection. Similarly, for co-expression experiments involving NETI and the Bas37 protein Alt ORF32, NAD⁺ levels were measured 30 minutes after induction of both NETI and the Alt protein.

### Genomic detection of ART within the BASEL collection

To identify ADP-ribosyltransferase (ART) proteins within the BASEL phage collection, profile HMM from the ADP-ribosyltransferase clan (CL0084) were used together with newly constructed profiles corresponding to the experimentally validated ModA and ModB ADP-ribosyltransferases. A systematic search of all open reading frames in the BASEL collection was performed using hmmsearch^55^. This analysis identified 75 ART-encoding ORFs across the collection. All ARTs are listed in Supplementary Table 1.

### *In-vitro* NADase assay using εNAD

NADase activity of SIRim-containing proteins was measured using a plate-reader-based ε-NAD fluorescence assay. Reactions (50 µL final volume) contained purified wild-type or mutant SIRim-containing protein (5 µM each) and 100 µM ε-NAD in reaction buffer (20 mM HEPES pH 7.5, 150 mM NaCl). Where indicated, ADP-ribose or Alt/Alt(E587Q/E589Q) were added to a final concentration of 1 mM or 5 µM respectively. Assays were conducted in black, clear-bottom, 96-well non-binding polystyrene plates (Corning). Fluorescence (λ_ex = 300 nm, λ_em = 410 nm) was monitored at 37 °C using a Tecan Infinite plate reader operating in kinetic mode with measurements every 60 s for 30 min.

### Phage replication kinetics

*E. coli* strains encoding validated SIRim-containing defense systems or the empty vector control were grown overnight in LB medium with appropriate antibiotics at 37°C with shaking. The following day, cultures were diluted 1:100 into fresh medium and grown to mid-exponential phase (OD₆₀₀ = 0.2). Cells were then infected with the phage against which the system confers protection, at a multiplicity of infection (MOI) of 10. Infected cultures were incubated at 37°C with shaking. At 0 and 120 minutes post-infection, 100 µL samples were collected, and chloroform was added to a final concentration of 4% (v/v). Samples were vortexed and centrifuged at 4,000 × g for 2 minutes, and the supernatant was recovered. Supernatants were serially diluted in LB medium, and phage titers were determined by small drop plaque assay over a sensitive strain.

### *In vitro* stimulation of NETI with cell lysates

T4-like phage-sensitive E. coli cells were grown in LB medium with appropriate antibiotics at 37°C with shaking to mid-exponential phase (OD₆₀₀ ≈ 0.2). Cultures were either left uninfected or infected with the phage at a multiplicity of infection (MOI) of 10. At 30 minutes post-infection (or the equivalent time point for non-infected cultures), cells were harvested by centrifugation and lysed by sonication in a lysis buffer (150 mM NaCl, 20 mM Tris-HCl pH 7.5). Lysates were clarified by centrifugation at 21,000 × g for 2 minutes at 4°C. Total protein concentration of each lysate was determined by absorbance at 280 nm, and lysates were normalized to 10 mg/mL. To generate the low-molecular-weight fraction, the infected lysate was filtered through a 3 kDa molecular weight cutoff centrifugal filter, and the flow-through (FT) was collected. Purified NETI protein (5 µM in the final volume) was incubated at 37°C for 20 minutes with one of the following conditions: (i) non-infected cell lysate (10 mg/mL), (ii) infected cell lysate (10 mg/mL, 30 min post-infection), or (iii) flow-through (<3 kDa fraction) of the infected lysate. NETI activation was assessed by measuring fluorescence upon addition of εNAD. Fluorescence (λ_ex = 300 nm, λ_em = 410 nm) was monitored using a Tecan Infinite plate reader operating in kinetic mode with measurements every 30 seconds.

### ADP-ribose dose-response

Purified NETI protein (5 µM final concentration) was incubated with increasing concentrations of ADP-ribose (0–4 mM). Directly after incubation, the NADase reaction was initiated by the addition of εNAD at a saturating concentration (500 µM, saturating substrate conditions for the SIRim domain). Fluorescence (λ_ex = 300 nm, λ_em = 410 nm) was monitored using a Tecan Infinite plate reader in kinetic mode at 37°C with measurements taken every 30 seconds. Initial velocities were extracted from the linear portion of each fluorescence curve and plotted as a function of ADP-ribose concentration. Data were fitted to a four-parameter logistic model to determine the half-maximal effective concentration (EC₅₀) of ADP-ribose for NETI activation.

### Transformation efficiency assay

In order to prepare electrocompetent cells, overnight cultures of *E. coli* strains encoding wild-type or mutant NETI were diluted 1:100 into 1 L of LB broth supplemented with 50 µg mL⁻¹ ampicillin and grown at 37 °C with shaking at 180 rpm until reaching mid-log phase (OD₆₀₀ ≈ 0.6). Cells were harvested by centrifugation and resuspended in an equal volume of ice-cold 10% (v/v) glycerol. The cells were washed twice with the same buffer and the final pellet was resuspended in 1 mL of ice-cold 10% glycerol. To transform the electrocompetent cells, 50 ng of plasmid DNA encoding RFP or the various ART constructs were electroporated under standard conditions. Immediately after electroporation, cells were recovered in 1 mL SOC medium and incubated at 37 °C for 1 h to allow expression of antibiotic resistance. Ten-fold serial dilutions of each transformation were plated onto LB agar containing 50 µg mL⁻¹ ampicillin and 50 µg mL⁻¹ kanamycin, 0.2% L-arabinose with or without 0.1 mM IPTG as indicated. Plates were incubated overnight at 37 °C, and colony-forming units (CFU mL⁻¹) were determined the following day.

### Purification of bacterial NETI

Recombinant full-length NETI used for structural and NAD-cleavage assays were purified by Ni²⁺-affinity chromatography followed by tag removal and a secondary Ni-NTA cleanup and exclusion size chromatography. For expression, an overnight culture of *E. coli* BL21(DE3) cells harboring the His₆–hSUMO–NETI expression plasmid was diluted 1:100 into 1L of LB broth supplemented with carbenicillin (50 µg/mL). Cultures were grown at 37 °C and induced with 0.5 mM IPTG at optical density (OD₆₀₀) of approximately 2. Induced cells were then incubated at 16 °C overnight. The next day, cells were harvested by centrifugation at 4 000g for 15 min, washed once with cold PBS. Cell pellets were resuspended in 40 mL lysis buffer (20 mM HEPES pH 7.5, 500 mM NaCl, 25 mM imidazole, and 1× cOmplete EDTA-free protease inhibitor) and lysed by sonication (20s ON, 10s OFF, 45% amplitude for 20 minutes). The lysate was clarified by centrifugation at 30 000 × g for 30 min at 4 °C, and the supernatant was filtered through a 0.22 µm membrane. Soluble fraction was applied to a Ni Sepharose 6 Fast Flow columns (Cytiva) pre-equilibrated with wash buffer (20 mM HEPES pH 7.5, 500 mM NaCl, 25 mM imidazole). After washing with 40 column volumes, bound proteins were eluted with elution buffer (20 mM HEPES pH 7.5, 500 mM NaCl, 500 mM imidazole). The eluted fractions were dialyzed overnight at 4 °C in the presence of hSENP2 protease (used at 1/50 relative to the protein to be cleaved). The dialyzed samples were passed through a pre-equilibrated Ni-NTA column to remove the protease, cleaved tag, and any contaminant protein. The eluted proteins were then applied to exclusion size chromatography (Superdex™ 200 Increase column) in 20 mM HEPES pH 7.5, 150 mM NaCl. The NETI-containing fractions were concentrated to approximately 1 mg/mL and stored in small aliquots at −80 °C.

### Purification of phagic Alt

Recombinant full-length Alt proteins used for NAD-cleavage assays were purified by Ni²⁺-affinity chromatography followed by tag removal using TEV and exclusion size chromatography. For expression, an overnight culture of *E. coli* BL21(DE3) cells harboring the His₆–TEV–Alt expression plasmid was diluted 1:100 into 1L of LB broth supplemented with carbenicillin (50 µg/mL). Cultures were grown at 37 °C and induced with 0.5 mM IPTG at optical density (OD₆₀₀) of approximately 0.6–0.8. Induced cells were then incubated at 16 °C overnight. The next day, cells were harvested by centrifugation at 4 000g for 15 min, washed once with cold PBS. Cell pellets were resuspended in 40 mL lysis buffer (20 mM HEPES pH 7.5, 500 mM NaCl, 25 mM imidazole, and 1× cOmplete EDTA-free protease inhibitor) and lysed by sonication. The lysate was clarified by centrifugation at 30 000 × g for 30 min at 4 °C, and the supernatant was filtered through a 0.45 µm membrane. Soluble fraction was applied to a Ni Sepharose 6 Fast Flow columns (Cytiva) pre-equilibrated with wash buffer (20 mM HEPES pH 7.5, 500 mM NaCl, 25 mM imidazole). After washing with 40 column volumes, bound proteins were eluted with elution buffer (20 mM HEPES pH 7.5, 500 mM NaCl, 500 mM imidazole). The eluted fractions was dialyzed overnight at 4 °C in the presence of TEV protease (Used at 1/50 relative to the protein to be cleaved) and applied to exclusion size chromatography (Superdex™ 200 Increase column) in 20 mM HEPES pH 7.5, 150 mM NaCl. Alt-containing fractions were then concentrated to 0.5 mg/mL and stored in small aliquots at −80 °C.

### Protein–protein interaction analysis by size-exclusion chromatography

Interaction between NETI and Alt was evaluated using analytical size-exclusion chromatography (SEC). Purified NETI, Alt, or equimolar mixtures of NETI and Alt were prepared in SEC running buffer (20 mM HEPES pH 7.5, 150 mM NaCl, 1 mM DTT). Samples (50–200 µL) were injected onto a pre-equilibrated Superdex 200 Increase 10/300 GL column operated on an ÄKTA chromatography system. Protein elution was monitored at 280 nm, and chromatograms obtained for NETI and Alt individually were compared with those of the mixed sample.

### Western blotting using anti mono-ADP-ribose antibodies

Western blotting was performed to detect mono-ADP-ribosylated proteins using an anti-mono-ADP-ribose antibody (Merck, MABE1076). Equimolar amounts of purified proteins (NETI, Alt, or the corresponding mutants at 5 µM) were resolved by SDS–PAGE and transferred onto PVDF membranes using the iBlot™ 3 following the manufacturer’s protocol. Membranes were blocked for 1 h at room temperature in 5% (w/v) BSA prepared in TBS-T (20 mM Tris-HCl pH 7.5, 150 mM NaCl, 0.1% Tween-20). Blots were incubated overnight at 4 °C with gentle agitation in primary antibody diluted 1:1000 in blocking buffer. After three washes in TBS-T, membranes were incubated for 1 h at room temperature with a goat anti-rabbit IgG secondary antibody conjugated to AlexaFluor 488 (Invitrogen, A-11034) used at 1:1,000. Following additional washes in TBS-T, fluorescent signal was detected using a Vilber Fusion Absolute imaging system.

### Cryo-EM grid preparation

For apo NETI, 3.5 µL of sample was applied to Quantifoil R1.2/1.3 UltraAu 200-mesh grids that had been glow-discharged at 3 mA for 90 s. Grids were blotted for 3.5 s at 8 °C and 100% relative humidity using a Vitrobot Mark IV with a blot force of 0, then plunge-frozen in liquid ethane. For ADPr-activated NETI, the sample was incubated with ADPr at a final concentration of 1 mM for 30 min before vitrification under the same conditions.

### Single particle cryo-EM data collection

Data collection was performed using a 300kV G4 Titan Krios electron microscope (Thermo Fisher) equipped with Falcon4i camera and a Selectris X energy filter using EPU for automated data acquisition at the Synchrotron SOLEIL. Data were collected at a nominal underfocus of −0.6 to −2.2 µm at a magnification of ×165,000, yielding a pixel size of 0.726 Å. For apo NETI, two datasets (1 and 2) were collected as movie stacks from two different grids, comprising 7,522 and 8,023 micrographs, respectively, and recorded as EER. Each movie stack was fractionated into 32 frames, corresponding to a total electron dose of 40 e⁻/Å². For ADPr-activated NETI, a single dataset was recorded as movie stacks with 34,059 micrographs and recorded as EER. Each movie stack was fractionated into 32 frames, corresponding to a total electron dose of 40 e⁻/Å².

### Single particle cryo-EM data processing

Data processing for both complexes was performed entirely in cryoSPARC. The processing workflows are presented in **Supplementary Figs. 4 and 5**, and cryo-EM validation parameters are provided in **Supplementary Table 3**.

For apo NETI, datasets 1 and 2 were processed independently through preprocessing, particle picking, and 2D classification. Gain correction and motion correction were performed using Patch Motion Correction, and contrast transfer function (CTF) parameters were estimated using Patch CTF Estimation. Initial particle picking using the Blob Picker was followed by template-based picking, yielding 2,200,019 and 1,637,521 particles for datasets 1 and 2, respectively. Particles were extracted in 320-pixel boxes and Fourier-cropped to 160 pixels. Two rounds of 2D classification retained 237,196 particles from dataset 1 and 343,605 particles from dataset 2. Particle stacks were further filtered by *ab initio* reconstruction and 3D classification, then merged and re-extracted in 320-pixel boxes at the original pixel size of 0.726 Å/pixel. Homogeneous refinement yielded a reconstruction at 3.01 Å resolution. Subsequent local and global CTF refinement, followed by non-uniform refinement with C2 symmetry imposed, improved the resolution to 2.75 Å.

For ADPr-activated NETI, a single dataset was processed using the same preprocessing, particle-picking, extraction, and 2D classification procedures as described for apo NETI, yielding 605,416 particles after two rounds of 2D classification. *Ab initio* reconstruction followed by 3D classification into 10 classes resolved three distinct conformational states: an activated state and two processing-like states, termed processing-like 1 and processing-like 2. The remaining low-resolution classes were excluded from further processing. Particles assigned to each state were re-extracted in 320-pixel boxes at the original pixel size of 0.726 Å/pixel and refined independently. The final reconstructions comprised 86,483, 171,832, and 82,183 particles and reached resolutions of 3.2, 2.63, and 2.9 Å for the activated, processing-like 1, and processing-like 2 states, respectively.

For all structures resolutions were determined using the Fourier shell correlation (FSC) threshold of 0.143 between independently refined half-maps.

### Model building and refinement

An AlphaFold3 model was used as the starting template and fitted into the corresponding high-resolution cryo-EM maps by rigid-body docking in ChimeraX. Each model was subjected to iterative rounds of restrained real-space refinement using phenix.real_space_refine in PHENIX and manual rebuilding in Coot. Model geometry was validated using MolProbity.

### Conservation mapping

Residue-level conservation was quantified from a multiple sequence alignment (MSA) using a normalized Shannon entropy metric. Shannon entropy was calculated as H = –Σ(p_i * log2(p_i)), where p_i is the frequency of residue i. Entropy values were normalized by the theoretical maximum for 20 amino acids (log2(20)) and converted to a conservation score using C = 1 – H / log2(20), such that fully conserved positions approach 1 and highly variable positions approach 0. Conservation was computed only for non-gap positions of the reference sequence. The resulting per-residue scores were mapped onto the corresponding protein structure in ChimeraX by assigning the conservation value to the B-factor field and visualizing it using a continuous color scale, enabling spatial interpretation of evolutionary constraints across the protein surface.

### Quantification of residue displacement between Apo and ADPR-bound structures

Residue-level structural displacement between the apo and ADP-ribose–bound states was quantified by calculating the three-dimensional positional shift of each Cα atom. Cartesian coordinates (x, y, z) were extracted for both structures, and the displacement for each residue was computed as the Euclidean distance between the apo and ADPR positions: Displacement = sqrt[(ADPR_x − Apo_x)² + (ADPR_y − Apo_y)² + (ADPR_z − Apo_z)²]. To evaluate intra-subunit rearrangements, corresponding subunits from the apo and ADPR-bound structures were first aligned, after which Cartesian coordinates were recursively extracted for each chain to compute chain-specific displacements. For total protein movement, coordinates were taken directly from the tetramer aligned structures to capture global conformational shifts. Residue-wise displacement values were averaged across chains and ranked to identify regions undergoing the largest structural changes upon ligand binding. The resulting per-residue displacement profiles were plotted as a function of amino-acid position to visualize both intra-subunit and whole-protein conformational responses to ADP-ribose binding.

### Dictyostelium discoideum growth

*Dictyostelium discoideum* strains were maintained following established procedures^69^. Cells were grown either axenically in HL5 medium or on bacterial lawns. For bacterial growth, SM agar plates were prepared and seeded with *E. coli* B/r from an overnight culture to generate a uniform lawn. *Dictyostelium* cells were transferred onto the bacterial lawn and incubated at 22 °C until expanding plaques formed. Amoebae were harvested from the plaque edge and washed repeatedly in phosphate buffer to remove residual bacteria. For axenic culture, washed cells were inoculated into HL5 medium at a starting density of approximately 1–2 × 10⁵ cells/ml and maintained at 22 °C with gentle shaking (120–180 rpm). Cultures were monitored by hemocytometer and diluted every 24–48 h to maintain exponential growth below 2 × 10⁷ cells/ml.

### Dictyostelium discoideum transformation

Transformation of Dictyostelium discoideum was performed using the standard electroporation procedure^70^. Initial plasmid pDM1047^71^ was a gift from Rob Kay (Addgene plasmid #108990). Cells grown axenically in HL5 medium were harvested during mid-log phase (typically 2–5 × 10⁶ cells/ml), washed three times in ice-cold H50 buffer (20 mM HEPES, 50 mM KCl, 10 mM NaCl, 1 mM MgSO₄, 5 mM NaHCO₃, pH 7.0), and resuspended at a final density of 1–2 × 10⁷ cells/ml. For each transformation, 800 µL of cell suspension was mixed with 5–10 µg of plasmid DNA in a pre-chilled electroporation cuvette (0.4 cm gap). Electroporation was carried out using two square-wave pulses at 0.85–1.0 kV with a 3 ms duration, separated by a 1 s interval. Cells were immediately transferred to fresh HL5 medium and allowed to recover for 24 h at 22 °C without selection. Transformants were selected by adding the appropriate antibiotic and maintained under continuous selection until clonal populations were obtained. Individual clones were isolated by plating on SM agar with *E. coli* B/r.

### Eukaryotic NETI NADase assay

NADase activity was measured in lysates from *Dictyostelium discoideum* AX4 cells carrying a chromosomal NETI disruption (Tn::NETI) complemented with a doxycycline-inducible NETI expression plasmid. Cells were grown axenically under standard conditions, and NETI expression was induced overnight by addition of doxycycline (10 µg/mL) where indicated. Cells were harvested, washed in ice-cold reaction buffer (20 mM HEPES pH 7.5, 150 mM NaCl), and lysed by sonication on ice (20s ON, 10s OFF, 45% amplitude, 2 minutes total time). Lysates were clarified by centrifugation and normalized to a protein concentration of 10 mg/mL prior to analysis. NADase activity was quantified using an ε-NAD fluorescence assay. Reactions (50 µL final volume) contained 40 µL of normalized lysate, 100 µM ε-NAD, and reaction buffer, with or without addition of ADP-ribose (1 mM). Assays were performed in black, clear-bottom, non-binding 96-well plates, and fluorescence (λ_ex = 300 nm, λ_em = 410 nm) was monitored at 37 °C using a Tecan Infinite plate reader in kinetic mode, with measurements taken every 60 s for 30 min. NADase activity was compared between doxycycline-induced and non-induced conditions, and between reactions containing or lacking ADP-ribose, to assess NETI-dependent and ADP-ribose-modulated hydrolysis of ε-NAD in *Dictyostelium* lysates.

### NETI phylogeny

Homologous sequences of NETI were retrieved using a profile HMM built from an alignment of NETI sequences encompassing both the macro and SIRim domains. Searches were performed against a local database corresponding to the one described in Bonhomme, Vaysset et al. (2025), which assembles 4,616 eukaryotic and 22,803 bacterial genomes from GenBank downloaded in January 2022, as well as 2,835 archaeal genomes, including GTDB (January 2023) and in-house genomes^9,57,58^, as well as against the NCBI non-redundant (nr) protein database and eukaryotic metagenome-assembled genomes^72^ (MAGs) from the Tara Oceans project. Hits were filtered using an E-value threshold of 1e-5. Retrieved sequences were clustered at 80% sequence identity and 80% coverage using MMseqs^59^, then aligned with FAMSA^73^ using either their macro, SIRim, or combined macro-SIRim domains depending on the considered tree. Maximum likelihood phylogenetic trees were inferred on non-trimmed alignments using IQTree2^64^ v2 with ModelFinder^65^ for substitution model selection under the BIC and ultrafast bootstrap approximation^66^ (UFBoot) with 1,000 replicates. The displayed tree corresponds to the consensus of multiple independent tree reconstructions, with bootstrap support values of 100% annotated on the eukaryotic clade branching within bacterial sequences, supporting the horizontal gene transfer scenario. Trees were visualized and annotated using iTOL v6^67^.

## Acknowledgements

We thank members of the MDM lab for their helpful comments on earlier versions of the manuscript. We are grateful to the Dictyostelium Stock Center for providing the Dictyostelium strains, and to Rob Kay for the pDM1047 plasmid (Addgene #108990). We thank the Institut Pasteur Molecular Biophysics Platform for assistance with biochemical analyses.

## Data availability

The cryo-EM density maps of NETI complexes have been deposited in the Electron Microscopy Data Bank (EMDB) under accession codes EMD-101019 (Apo state), EMD-101078 (Activated state), EMD-101020 (Processing state 1), and EMD-101077 (Processing state 2). The corresponding atomic models have been deposited in the Protein Data Bank (PDB) under accession codes 51BV (Apo state), 51EL (Activated state), 51BX (Processing state 1), and 51EK (Processing state 2). All other data supporting the findings of this study are available within the article and its Supplementary Information.

## List of Supplementary files

### Supplementary Figures

Supplementary Figure 1 – Plaque assay on newly validated SIRim-containing defense systems

Supplementary Figure 2 – Growth curves on newly validated SIRim-containing defense systems

Supplementary Figure 3 – NETI in-vivo and in-vitro assays

Supplementary Figure 4 – CryoEM workflow allowing the determination of apo-NETI

Supplementary Figure 5 – CryoEM workflow allowing the determination of ADP-ribose stimulated NETI structures

Supplementary Figure 6 – Structural analysis of NETI activation

Supplementary Figure 7 – Phylogeny of NETI across domains of life

### Supplementary Tables

Supplementary Table 1 – SIRim detection and phylogeny

Supplementary Table 2 – NETI phylogeny

Supplementary Table 3 – CryoEM

Supplementary Table 4 – Strains, plasmids and oligos

**Supplementary Figure 1.**
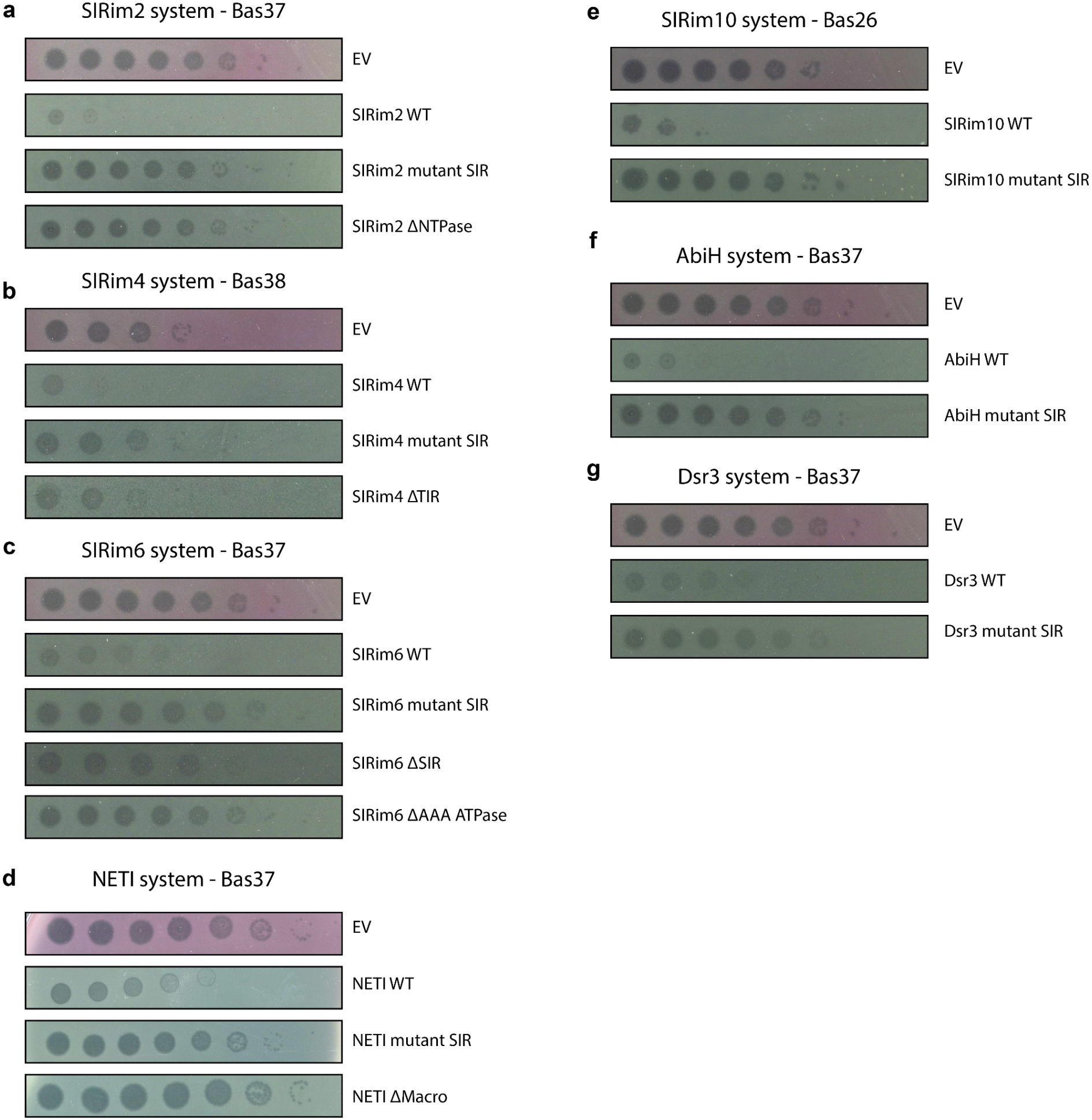
– (a-g). Plaque assays of the validated defense systems and their corresponding mutants, demonstrating the requirement of all domains for antiphage activity. For each defense system, one representative phage against which the WT system confers protection was selected. Images are representative of three independent biological replicates.

**Supplementary Figure 2.**
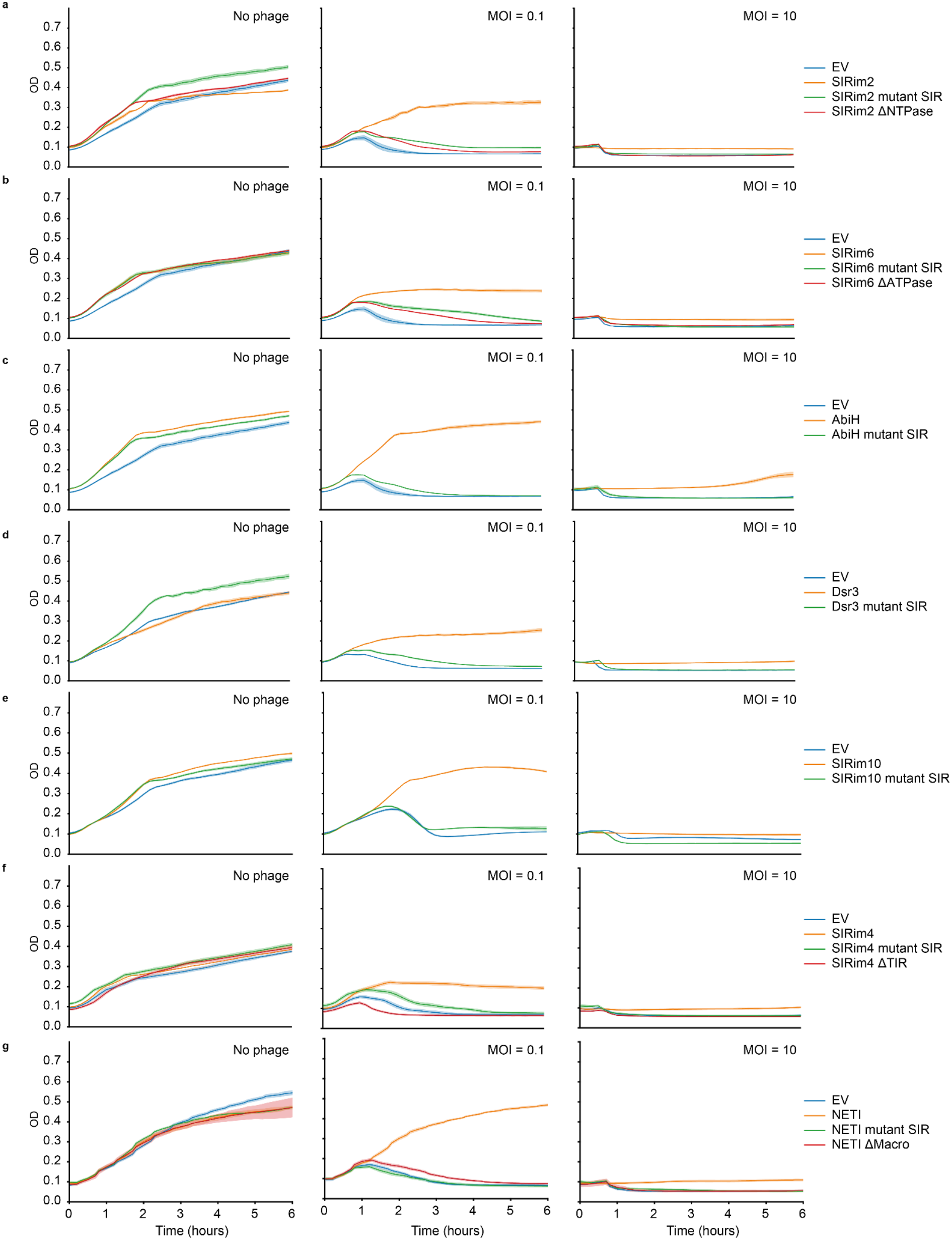
– (a-g). Growth curves of E. coli expressing the validated SIRim-containing defense systems and their corresponding mutants, following phage infection at MOIs of 0, 0.1, and 10. For each defense system, one representative phage against which the system confers protection was selected. Data are presented as mean ± s.d. (n = 3 biological replicates).

**Supplementary Figure 3.**
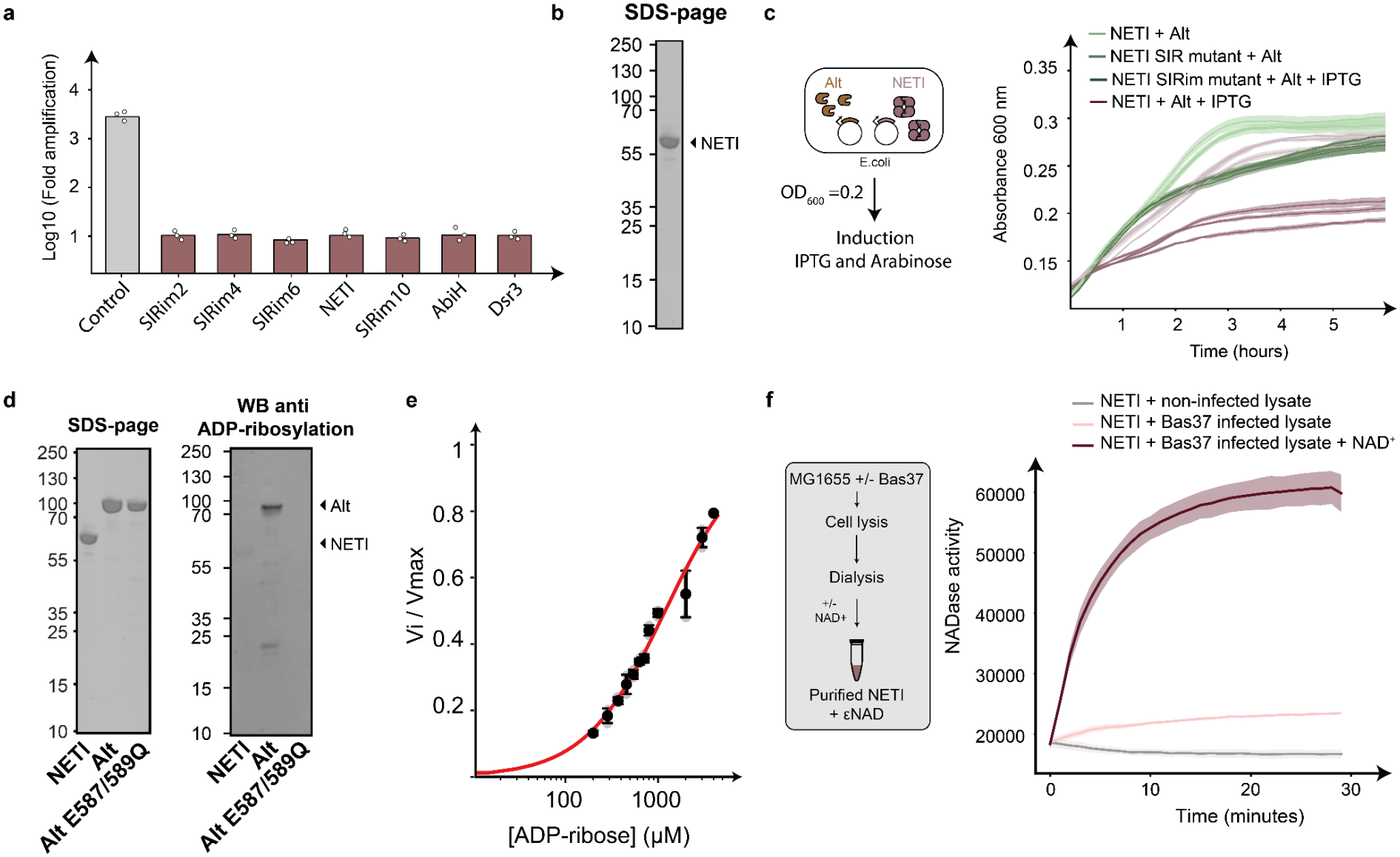
– **a.** Phage amplification assay monitoring phage replication following infection (MOI = 10) of *E. coli* harboring validated SIR domain-containing defense systems. Phage titers were quantified by plaque-forming units (PFU/mL) at 0 and 120 minutes post-infection. Data represent n = 3 biological replicates; mean ± s.d. **b.** Coomassie-stained SDS-PAGE analysis of purified recombinant NETI protein. Molecular weight markers are indicated on the left (kDa). **c,** Growth curves of *E. coli* cells co-expressing NETI with either RFP (red fluorescent protein; control) or Alt (orf32). Cell density (OD₆₀₀) was monitored over time following induction. Data represent n = 3 biological replicates; mean ± s.d. **d.** SDS-PAGE and anti-mono-ADP-ribose western blot analysis of NETI and Alt wild-type or Alt E587Q/E589Q mutant proteins. **e.** Dose-response analysis of ADP-ribose-mediated NETI activation. Data were fit to a four-parameter logistic curve to determine EC₅₀. Error bars represent s.d. (n = 3). **f.** Fluorescence-based NADase activity measurement of NETI incubated with lysates from E. coli cells that were either uninfected (mock) or infected with phage, in the absence (−) or presence (+) of exogenous NAD⁺ supplementation. Data represent n = 3 biological replicates; mean ± s.d.

**Supplementary Figure 4.**
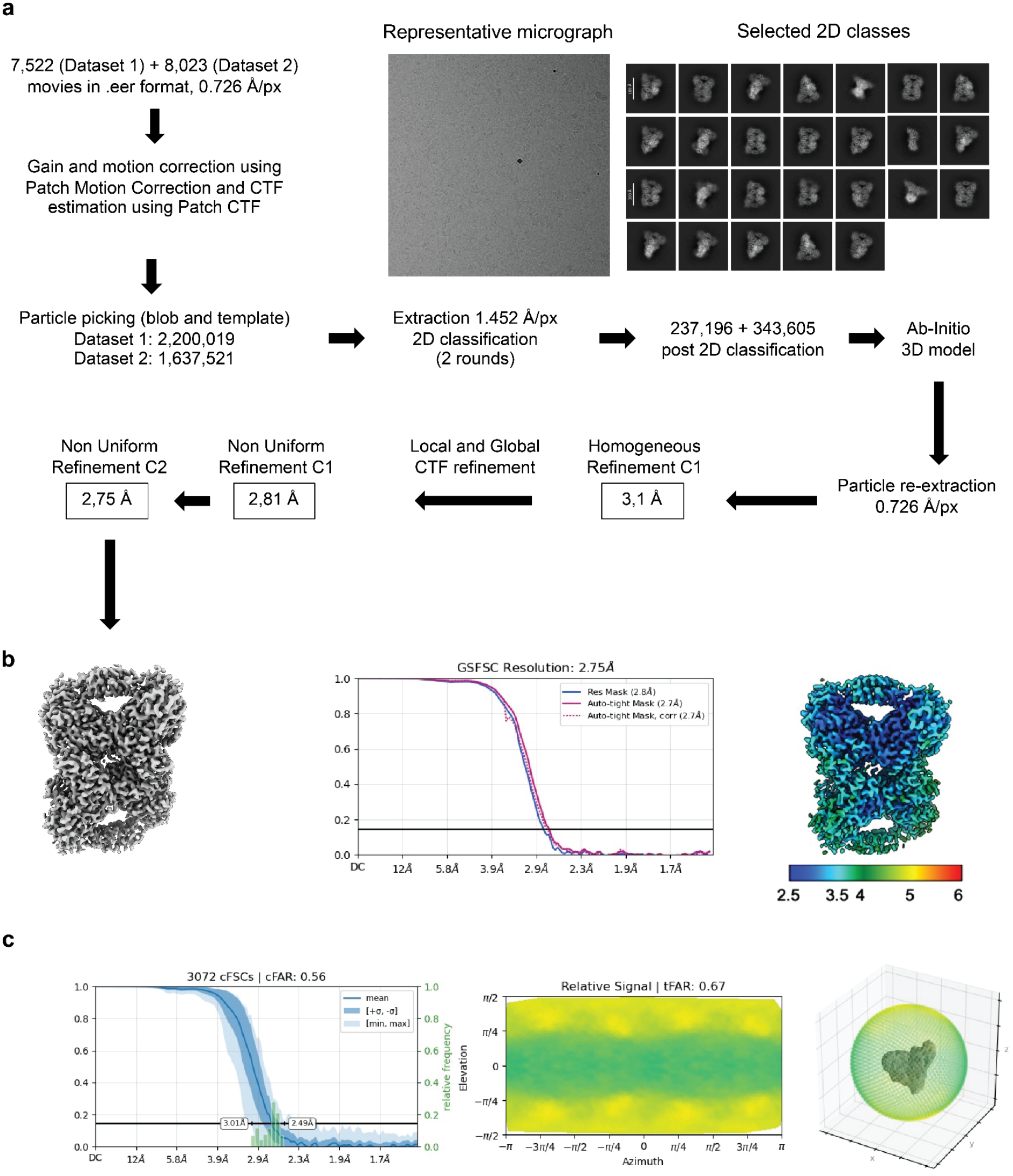
– Cryo-EM reconstruction of apo NETI. **a.** Representative cryo-EM micrograph and workflow of the datasets’ processing showing the selected reference-free 2D class averages of apo NETI. **b.** Cryo-EM density map of the apo NETI tetramer reconstructed at an overall resolution of 2.75 Å, as determined by gold-standard Fourier shell correlation (FSC) using the 0.143 criterion. The corresponding FSC curves and local resolution distribution mapped onto the cryo-EM density are shown. **c.** Assessment of directional resolution anisotropy using 3D-FSC analysis, showing the directional FSC curves, relative signal distribution and three-dimensional representation of directional sampling.

**Supplementary Figure 5.**
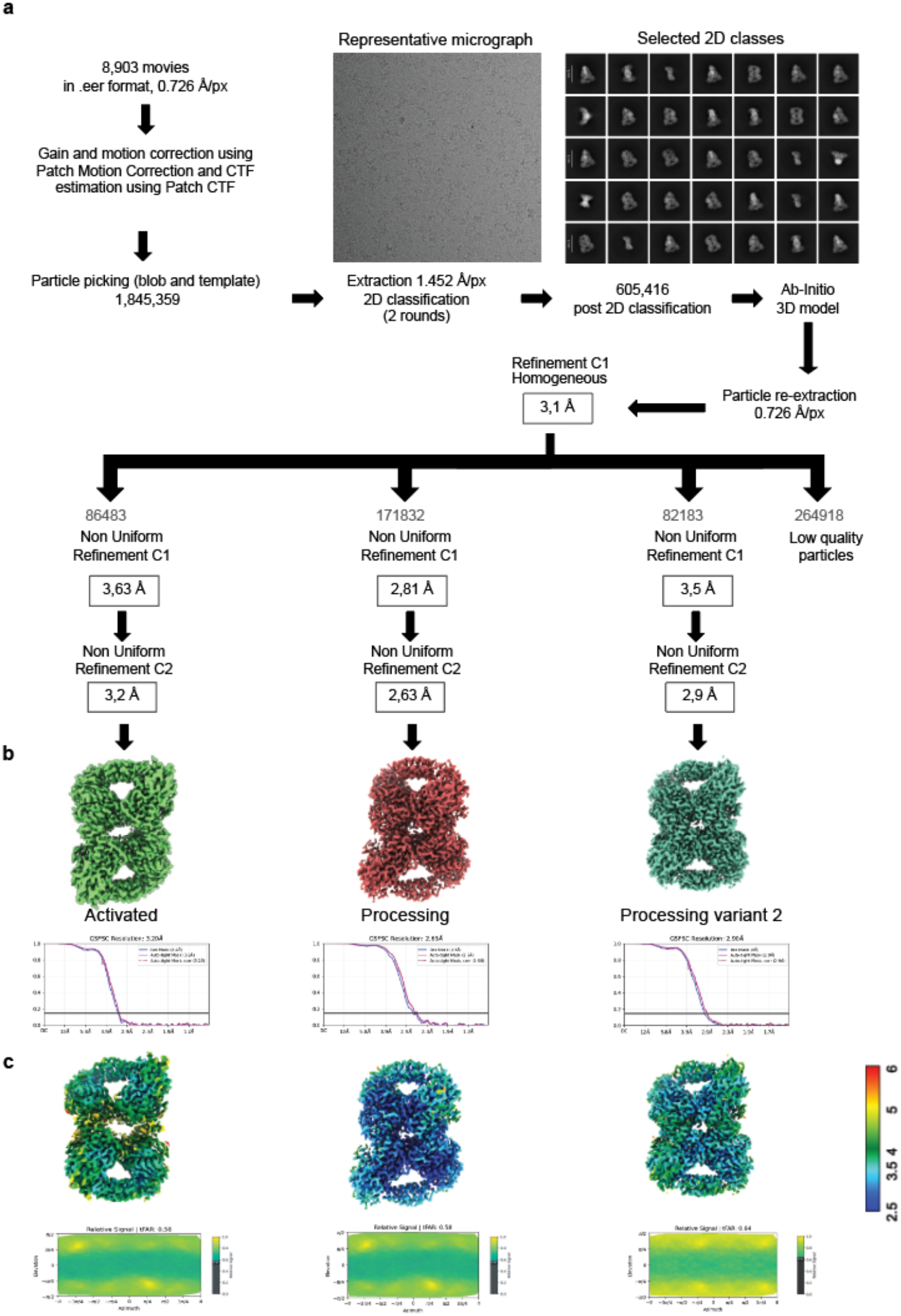
– CryoEM analysis of ADP-ribose bound NETI. **a.** Representative cryo-EM micrograph and workflow of the dataset processing showing the selected reference-free 2D class averages of ADP-ribose-bound NETI. **b.** Cryo-EM density map of the three conformational states of NETI tetramer determined in the ADP-ribose stimulated dataset as determined by gold-standard Fourier shell correlation (FSC) using the 0.143 criterion. The corresponding FSC curves and local resolution distribution mapped onto the cryo-EM density are shown. **c.** Assessment of directional resolution anisotropy using 3D-FSC analysis, showing the directional FSC curves, relative signal distribution and three-dimensional representation of directional sampling.

**Supplementary Figure 6.**
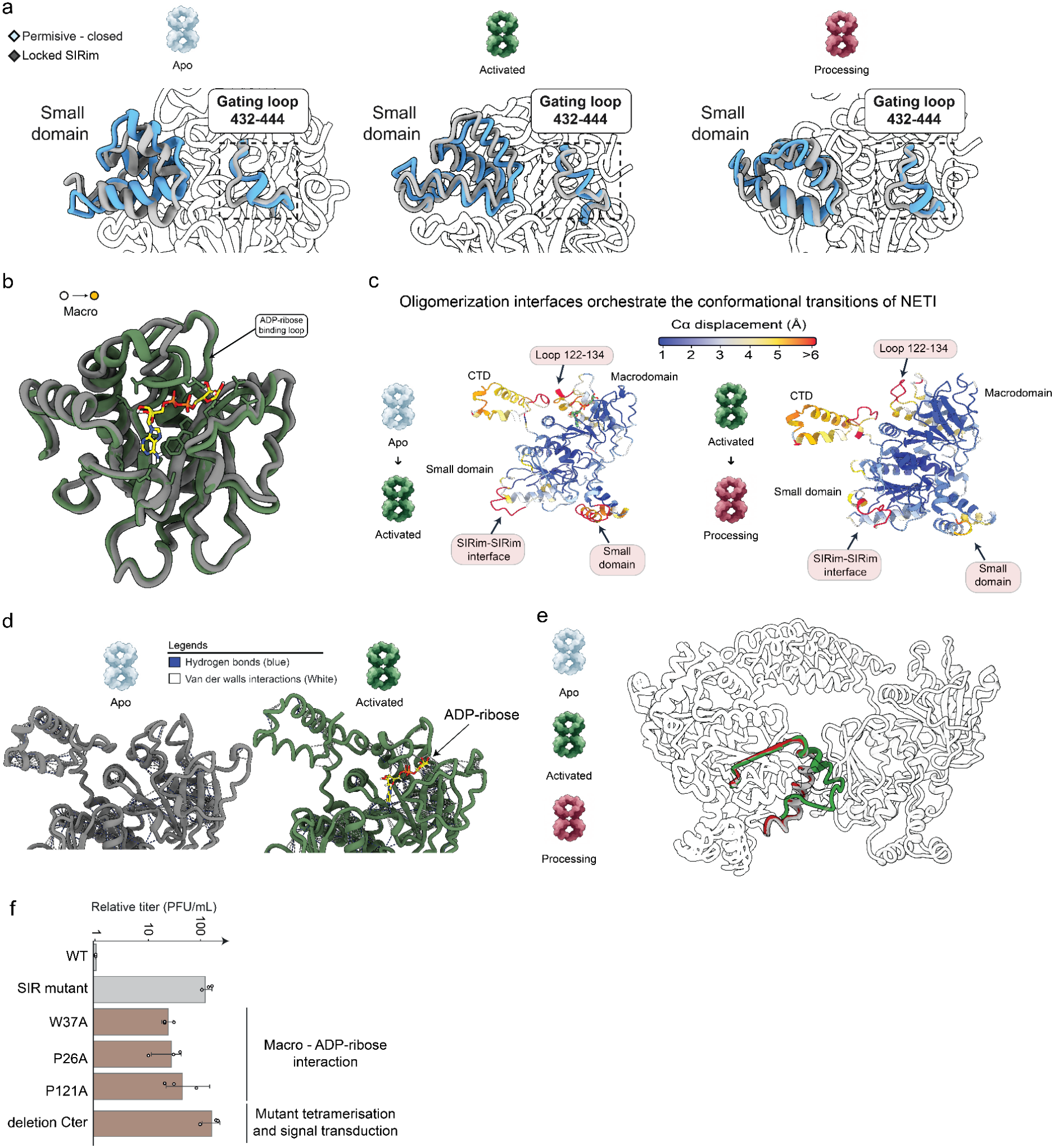
– **a.** Comparison of the gating asymmetry across the three resolved conformational states. The permissive (closed) state of SIRim is shown in blue and the locked state in grey. **b.** Structural comparison of the macrodomain between the apo conformation and the ADP-ribose-bound, activated conformation of NETI. **c.** Cα displacement plots between subunits of the NETI tetramer, comparing the apo-to-activated transition (top) and the activated-to-processing transition (bottom). **d.** Structural comparison of the apo and activated NETI structures, with an enlarged view of the macro–CTD interactions. Hydrogen bonds are shown in blue and van der Waals interactions in white. **e.** Structural superposition of residues 350–380 across all three conformational states, highlighting the conformational rearrangement within each subunit. The apo, activated, and processing states are coloured grey, green, and red, respectively; the backbone of the rest of the protein is rendered transparent for reference. **f.** Plaque-forming units (PFU) measured for NETI mutants within the macrodomain (W37A, P26A and P121A) and C-terminal bundle regions (CTD deletion), reported relative to wild type.

**Supplementary Figure 7.**
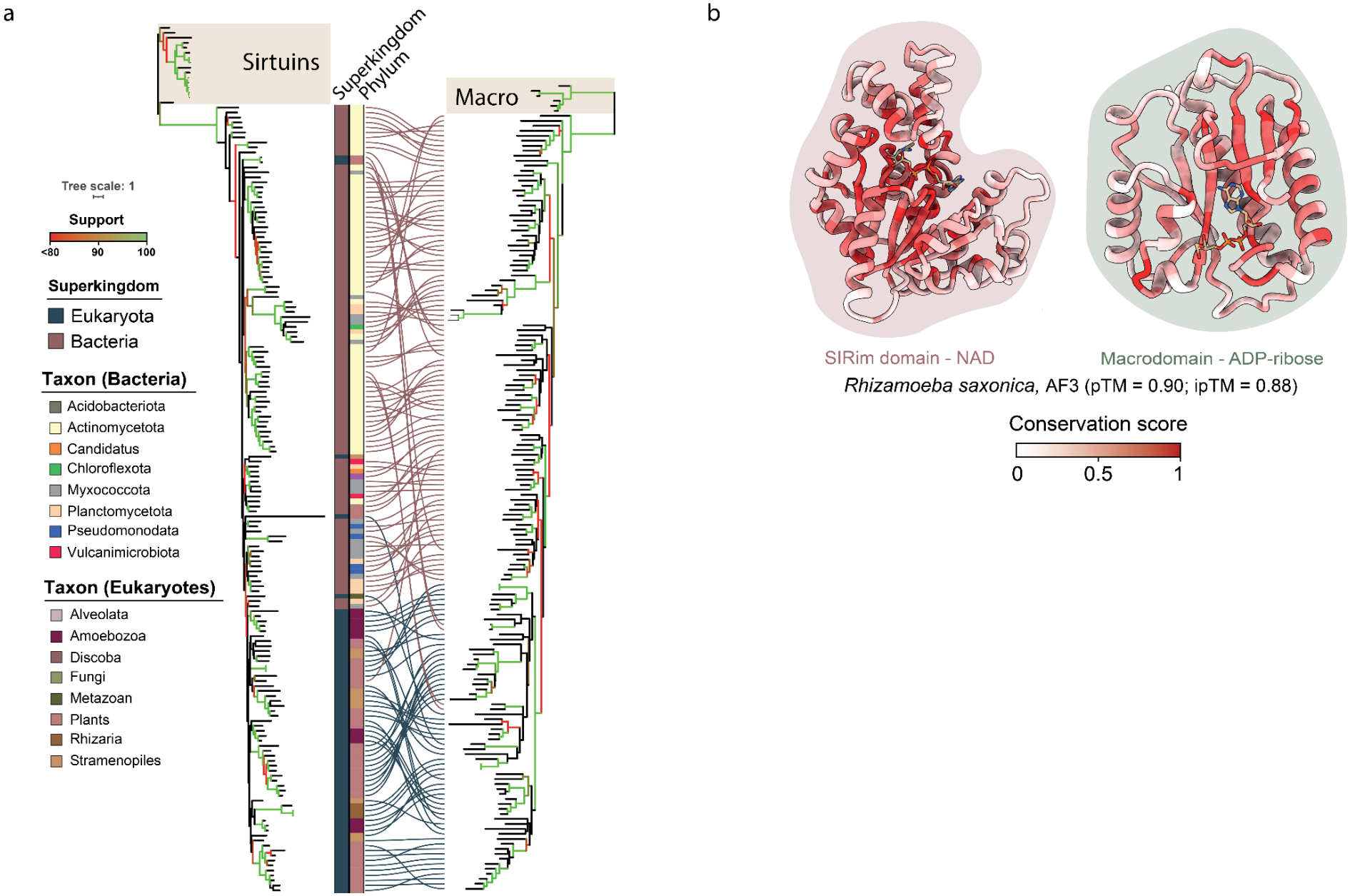
– **a.** Tanglegram of the NETI SIRim domain–based tree (left) and macrodomain-based tree (right). Both trees are rooted using sirtuins and classical macrodomains as outgroups, respectively. Branch support values (UFBoot) are shown using red–green shading. Blue and red connecting lines link the SIRim and macrodomain from the same homologues between the two trees, with blue indicating eukaryotic homologs and red indicating bacterial homologs. **b.** Per-residue conservation within the macrodomain and SIRim domains across domains of life. Conservation was quantified using a conservation score derived from normalized Shannon entropy, with higher values indicating greater conservation.

